# IgM Antibodies Against Aberrant Glycans in IgAN Pathogenesis

**DOI:** 10.64898/2026.11.30.768149

**Authors:** Rajindra P. Aryal, Yasuyuki Matsumoto, Collin Ballard, Jamie Heimburg-Molinaro, Lauren E. Pepi, Akul Y. Mehta, Elliot L. Chaikof, Richard D. Cummings

## Abstract

IgA nephropathy (IgAN) is the most common form of glomerulonephritis worldwide. IgAN pathogenesis is defined by granular mesangial deposition of circulating immune complexes (CICs) containing an abnormal O-glycosylated glycoform of IgA1 (galactose-deficient IgA1 or Gd-IgA1), whose hinge region contains the Tn antigen (GalNAcα1-Ser/Thr). Here we demonstrate that, contrary to prior assumptions in the field, IgM antibodies, but not IgG, directly bind to the Tn antigen in IgA1 and lead to the formation of circulating immune complexes (CICs). The anti-Tn IgM derived from CICs binds to human renal mesangial cells (HRMCs), which cryptically express the Tn antigen on multiple surface glycoproteins, providing a possible molecular basis for CICs deposition in the mesangium. Furthermore, anti-Tn IgM is mitogenic toward HRMCs, whereas IgG and IgA1 from the CICs lack mitogenic activity. Importantly, glycomimetic compounds modeled after Tn antigen inhibit IgM interaction with HRMCs and its mitogenic activity. These results define key molecular players in CIC formation and their activities toward HRMCs, and suggest a potential strategy to diminish CIC formation and its deleterious impact on the mesangium in IgAN pathogenesis.

## Introduction

Immunoglobulin A Nephropathy (IgAN) is the most prevalent primary glomerulonephritis worldwide (at least 2.5/100,000), in which patients may develop end-stage renal disease (ESRD) within 10-20 years of diagnosis (1–5). The prevalence of IgAN is likely under-represented as early IgAN detection, without renal biopsy, is often missed (6). The majority of IgAN cases occur sporadically, with only a small number of cases associated with family clusters (7–9). Interestingly, variable clinical manifestations have been observed in patients with IgAN, in which patients present asymptomatic microscopic or sporadic macroscopic hematuria with normal kidney function to rapidly aggressive glomerulonephritis (10). The onset of disease or recurrent episodes of macroscopic hematuria often coincide with mucosal infections related to the upper respiratory and GI tracts (11–13).

While the main underlying cause and the pathogenesis of the majority of primary IgAN cases worldwide are unclear, a key component of IgAN is an unusual glycoform of IgA1, which lacks galactose on its O-glycans in the hinge region (HR), and is termed galactose-deficient IgA1 (Gd-IgA1); this glycoform contains multiple Tn antigens GalNAcα1-Ser/Thr (14–19). Based on decades of both clinical and laboratory research, a multi-hit hypothesis has been proposed for IgAN pathogenesis (20, 21), in which IgAN patients develop autoantibodies that recognize Gd-IgA1, forming circulating immune complexes (CICs), that ultimately deposit in the glomerular mesangium. This process activates mesangial cells, leading to inflammation ultimately responsible for IgAN (14, 21–26). The deposition of complement within these complexes leads to eventual scarring and irreversible renal damage resulting in ESRD (27). However, despite this being a model, little is known about the nature of Gd-IgA1-containing CICs and how they deposit in the human renal mesangial cells, and how they cause the pathology.

IgA1 is a unique immunoglobulin; unlike IgA2, it contains an *O*-glycosylated HR, in which multiple Ser/Thr residues are modified to contain the core 1 O-glycan (Galβ1-3GalNAcα1-*O*-Ser/Thr), and often the Tn antigen which lacks the galactose (Gal) (14–16, 18, 19). The Tn antigen is rarely found in normal human tissue, and thus, the mechanism for its formation and presence in the HR of IgA1 is unclear. The biosynthesis of core 1 involves the T-synthase that modified the Tn antigen with galactose, but the T-synthase requires a unique molecular chaperone Cosmc for its fully active form. Regarding the formation of Gd-IgA1 evidence has pointed to altered expression of the X-linked gene for Cosmc *C1GALT1C1* (28–30). Indeed, C*1GALT1C1* has been identified as a risk locus for IgAN (31). Our studies on patients with congenital mutations in *C1GALT1C1*, which have high levels of Gd-IgA1, are consistent with the pathology associated with this glycoform, as the male patients developed acute kidney injury (AKI) with significantly increased Gd-IgA1 in serum (32), further suggesting the possibility of Cosmc involvement in IgAN. In IgAN patients, many biochemical studies suggest that IgA1 serum levels are above normal levels, concomitant with the elevation of the Gd-IgA1 (7, 14, 17, 21–23, 25, 33, 34). However, such elevated levels of Gd-IgA1 are not sufficient for IgAN pathogenesis (35, 36). Collectively, the HR of Gd-IgA1 can serve as the antigen for recognition by anti-Tn antibodies, generating pathogenic CICs responsible for IgAN pathogenesis.

Mounting evidence suggests that recurrent infection by microorganisms and parasites, and insect bites contributing to the increased pool of anti-Tn antibodies that could potentially interact with Gd-IgA1 to form pathogenic CICs (14, 26, 37–42). While there is significant evidence that IgM is found in Gd-IgA1 deposits in renal biopsies of patients with IgAN (43–45), there are also models of disease in which the antibodies to the Gd-IgA1 are IgG (46). Thus, the nature of anti-Tn antibodies and how they interact with Gd-IgA1 are unclear and remain to be clarified.

A key aspect of pathogenesis in IgAN is the deposition of immune complexes in the glomeruli and subsequent damage to the mesangium (35, 47). Such deposits can trigger the proliferation of mesangial cells along with chronic inflammatory insults. The multicellularity of the mesangium triggered by these immune complexes, results in glomerulosclerosis and scarring. We previously showed that CICs isolated from IgAN patients could bind to mesangial cells *in vitro* and could trigger their proliferation (34). However, the mechanistic nature of the interaction of CICs with the mesangium is unclear.

To gain deeper insights into the potential role of anti-Tn CICs in IgAN pathogenesis, here we characterized megadalton-sized CICs from IgAN patient sera. We defined the major antibody components, including Gd-IgA1, IgM, and IgG, which are together in large macromolecular complexes. We purified each antibody component to homogeneity and tested their interactions. We found that there are no differences in Tn antigen on IgA1 between healthy and IgAN patients. Our results show that the major anti-Tn component that directly binds to the Gd-IgA1 within those complexes is an IgM. We also found no differences in the Tn antigen on IgA1 between healthy and IgAN patients. Furthermore, we showed anti-Tn IgM can bind to cultured HRMCs in a GalNAc-dependent manner and stimulate their proliferation. We revealed that HRMCs express cryptic levels of Tn antigen on multiple glycoproteins. These findings further our understanding of the molecular basis for potential CICs deposition in the glomerular mesangium, which may contribute to the pathogenesis of IgAN, suggesting new possibilities for diagnosis and treatment.

## Results

### Assembly of CICs in IgAN includes Gd-IgA1, IgM, and IgG antibodies

We reported previously that purified anti-Tn CICs greater than 1.2 megadalton (MDa) size from IgAN patient serum and found that Gd-IgA1, IgM, and variable amounts of IgG are present in the CICs (34). However, it is unclear how these components interact within the complex, particularly with the Tn antigen expressed on the HR of Gd-IgA1 (**Fig. 1A**), the exact nature of anti-Tn antibody that binds to Gd-IgA1, and how they assemble into large megadalton CICs. To address these questions, we prepared a high-density Tn(+) matrix using asialo-bovine submaxillary mucin (AS-BSM), which contains highly clustered Tn antigen within the mucin backbone, that potentially mimics the HR of Gd-IgA1 (**Fig. 1A** and **B)** and serves as a scaffold to affinity purify anti-Tn antibodies from human serum (17, 29, 34). Using such a Tn(+) matrix, we purified anti-Tn CICs from the sera of both healthy controls and IgAN patients. We analyzed purified CICs using reducing SDS-PAGE-silver stain (**Fig. 1C**), and showed that the predominant components are IgM, IgA1, and IgG (variably present), which is consistent with our prior study (34). The IgAN patient material had elevated IgA levels, as might be expected. To study the nature of IgM interaction with Gd-IgA1 in addition to IgG, we used an anti-IgM antibody to directly immunoprecipitate the IgM from these CICs preparations obtained from both healthy controls and IgAN patients. Analysis of pull-down materials revealed that IgM from IgAN patients, compared to healthy controls, is pulled down along with Gd-IgA1 and IgG (**Fig. 1D**). It is notable that the Gd-IgA1 is stained with VVA, a plant lectin that recognizes the Tn antigen, and is seen in sera from both healthy and IgAN donors, although the VVA staining appears to be elevated in IgAN samples. The results suggest that IgM is associated with either Gd-IgA1 or IgG or both.

**Fig. 1.**
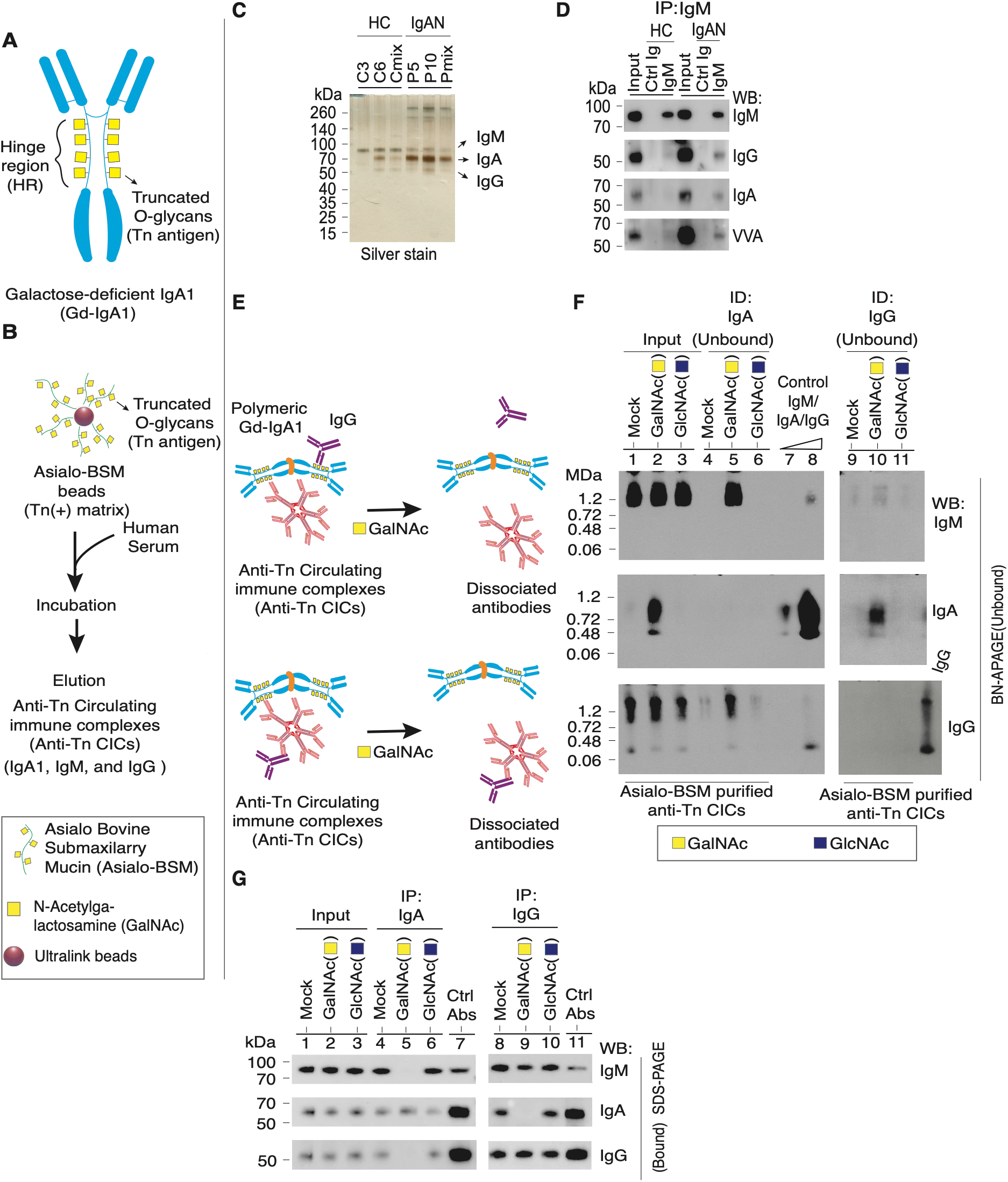
CICs in IgAN: Gd-IgA1, IgM, and IgG, and the dissociation of the CICs by Tn antigen glycomimetic. **(A**) Cartoon representation of Gd-IgA1 showing Tn antigens on the hinge region (HR). (**B**) Scheme of anti-Tn CICs purification from human serum using asialo-BSM beads (Tn (+) matrix). **(C)** Anti-Tn CICs purified from healthy controls (HC) (C3, C6, Cmix) and IgAN patients (P5, P10, Pmix) analyzed on SDS-PAGE followed by silver staining. Arrows, IgM, IgA, and IgG. (**D**) Purified Anti-Tn CICs from HC (Cmix) and IgAN (Pmix) serum immunoprecipitated with goat anti-human IgM beads and analyzed by SDS-PAGE western and lectin blots as shown on right. Isotype goat IgG beads used as a negative control. (**E**) Experimental scheme of characterizing macromolecular anti-Tn CICs using GalNAc and their possible dissociated components and their complexes. (**F)** Native gel analysis of CICs. Tn(+) matrix purified anti-Tn CICs from IgAN patients’ serum analyzed using BN-APAGE-WB probed for IgM, IgA, and IgG containing CICs. Purified anti-Tn CICs from IgAN serum (P3) treated with either mock (lane 1), or GalNAc (lane 2), or control GlcNAc (lane 3) followed by immunodepletion (ID) with anti-human IgA as shown (lanes 4, 5, and 6). Input, unbound, and control antibodies as shown (top) analyzed using BN-APAGE WB system and probed for IgM, IgA, and IgG as indicated at right. At left, megadalton molecular weight (MDa) marker. Lanes 7 and 8, serve as control IgM, IgA, and IgG of varying concentrations. Total purified IgM from serum used as pentameric IgM control. In lanes 9, 10, and 11, purified anti-Tn CICs (P3) immunodepleted with IgG. (**G**) Input, immunoprecipitated (IP) materials (bound) from **F** and controls analyzed on SDS-PAGE-WB probed as shown at right. C (Healthy), P (IgAN Patient), Pmix (pooled with P1-P10, 10 IgAN patients), Cmix (Pooled C1-C10, 10 healthy individuals). Experiments in **C** (n=2), **D**, **F**, and **G** (n=3) performed.

To investigate the interactions of Gd-IgA1 with IgM and/or IgG within anti-Tn CICs, we purified anti-Tn CICs from IgAN patient sera, treated with either α-methylGalNAc (GalNAc, glycomimetic compound which mimic Tn antigen), which dissociates the GalNAc-dependent interactions, with some of the possibilities depicted (**Fig. 1E**), or with α-methylGlcNAc (GlcNAc), an isomeric compound not expected to have an effect followed by immunodepletion using anti-IgA beads. We resolved input and immunodepleted materials on blue native-agarose polyacrylamide gel electrophoresis (BN-APAGE) system, which resolves large native protein complexes up to 6 MDa or higher (48) and probed for IgM, IgA, and IgG complexes. We observed that anti-Tn CICs migrated predominantly as large macromolecular weight complexes >1.2 MDa, as probed by anti-IgM and anti-IgG (**Fig. 1F**, lanes 1-3, top and bottom panels). IgA1 within the CICs probed with anti-IgA1 in BN-APAGE system, were not readily detectable (lane 1, mock, middle panel, probed with IgA), indicating the IgA1 epitope is relatively inaccessible in native complexes for WB detection. Consistent with this prediction, we were able to detect the IgA1 from the complexes after dissociative treatment with the hapten GalNAc (**Fig. 1F**, lanes 2; 7-8 control, middle panel, IgA), but not with either mock treatment or with a non-hapten GlcNAc (**Fig. 1F**, lanes 1 and 3, middle panel, IgA). These results demonstrate that dissociated IgA1 from anti-Tn CICs is likely polymeric in nature, as it migrates as ∼480kDa and higher (**Fig. 1F**, lane 2, middle panel, IgA). Interestingly, quantitative immunodepletion of CICs containing IgA1 revealed co-depletion of all IgM and IgG CICs (**Fig. 1F**, lane 4, unbound, all panels). In parallel, treatment with GalNAc, but not with the control GlcNAc, did not result in co-depletion of IgM and IgG CICs (**Fig. 1F**, lanes 5-6, unbound, all panels). These results indicate that both IgM and IgG are exclusively complexed with IgA1 and GalNAc dissociates Gd-IgA1 from the anti-Tn CICs.

Next, we investigated IgG-containing CICs and their association with IgA1, similar to the IgA1 immunodepletion study (**Fig. 1F**, left). For this, we treated the purified anti-Tn CICs with either mock, GalNAc or GlcNAc, and immunodepleted for IgG-containing anti-Tn CICs using anti-IgG beads (**Fig. 1F**, right). Similar to IgA1 ID, immunodepletion of anti-Tn CICs with IgG showed co-depletion of the majority of both IgM and IgA1 CICs, confirming that IgG, IgM, and IgA1 are together within the anti-Tn CICs; this data also indicates that there are no detectable independent IgM-IgA1 complexes (**Fig. 1F**, lane 9, all panels). Interestingly, both GalNAc and GlcNAc-treated samples did not dissociate the IgM and IgG, but only GalNAc was able to dissociate Gd-IgA1 from the anti-Tn CICs (**Fig. 1F**, lanes 10-11, all panels). These data also show that the interaction between IgM and IgG is independent of the Tn antigen.

In parallel, we also analyzed immunoprecipitated materials (IP: bound fractions) obtained from both IgA and IgG immunoprecipitation experiments (**Fig. 1F**) using SDS-PAGE-WB probed for IgM, IgA, and IgG. As expected, we observed immunodepleted IgM, IgA, and IgG as seen in BN-APAGE results (**Fig. 1F**) being immunoprecipitated (**Fig. 1G**, lanes 4-6, 8-10, all panels), indicating that all components IgA1, IgM, and IgG are together in the immune complexes. These collective results demonstrate that Gd-IgA1 is present within large CICs containing both IgM and IgG, and that the glycomimetic compound GalNAc can dissociate Gd-IgA1 from the IgM and IgG immune complexes.

### IgM, but not IgG, of the anti-Tn CICs directly interacts with Gd-IgA1

To gain insight into the interaction between IgM, Gd-IgA1, and IgG present within the purified anti-Tn CICs, we purified both IgM and IgG from anti-Tn CICs to homogeneity by utilizing their molecular mass differences and then we tested individually for their interaction with Gd-IgA1. To purify each component, we first treated the anti-Tn CICs with low pH (glycine-HCl, pH 2.7) (49), which disrupts protein-protein interactions, and under the same dissociating condition, performed glycerol gradient ultracentrifugation to separate individual immunoglobulin isotypes based on their molecular mass (components of anti-Tn CICs: 900 kDa, IgM; 150 kDa, IgG; 300 kDa, IgA1) (**Fig. 2A**). Fractions (fr.) were collected and then neutralized to promote their native functional states. Such collected fractions were analyzed on SDS-PAGE-WB and probed for IgM, IgG, and IgA (**Fig. 2B-D**). With this approach, IgM and IgG antibodies were specifically separated into different fractions (IgM in fr. 3 and 4, upper panel; IgG predominantly in fr. 1, middle panel) (**Fig. 2B**). We also observed IgA1 in fr. 2 and some in fr. 3 under dissociating conditions (**Fig. 2B**, bottom panel). In parallel, we also performed glycerol gradient ultracentrifugation in neutral condition (pH 7.2), where we observed a wider distribution of IgM (**Fig. 2C**, fr. 3-5, upper panel). We did not detect any IgG or IgA1 in any fractions (**Fig. 2C**, middle and bottom panel), indicating that both IgG and IgA1 in neutral conditions remained associated with IgM and possibly dispersed together with IgM in low abundance. We also used acidic glycerol gradient centrifugation for control IgG (Remab6) and IgM (ReBaGs6), which we recently generated (both antibodies bind Tn antigen (50)), and found IgG and IgM clearly separated (**Fig. 2D),** as in **2B**. Next, we tested the purity of both IgM (fr. 4) and IgG (fr. 1), (fr. 1 was further purified using protein A beads to remove any possible contaminating IgA) from **Fig. 2B** by silver staining, resulting in purification of IgG and IgM to homogeneity (**Fig. 2E**), which is also confirmed by SDS-PAGE-WB analysis as indicated (**Fig. 2F**). These results confirm that anti-Tn CICs contain IgM, IgA1, and IgG, and that IgM and IgG can be purified to homogeneity from anti-Tn CICs.

**Fig. 2.**
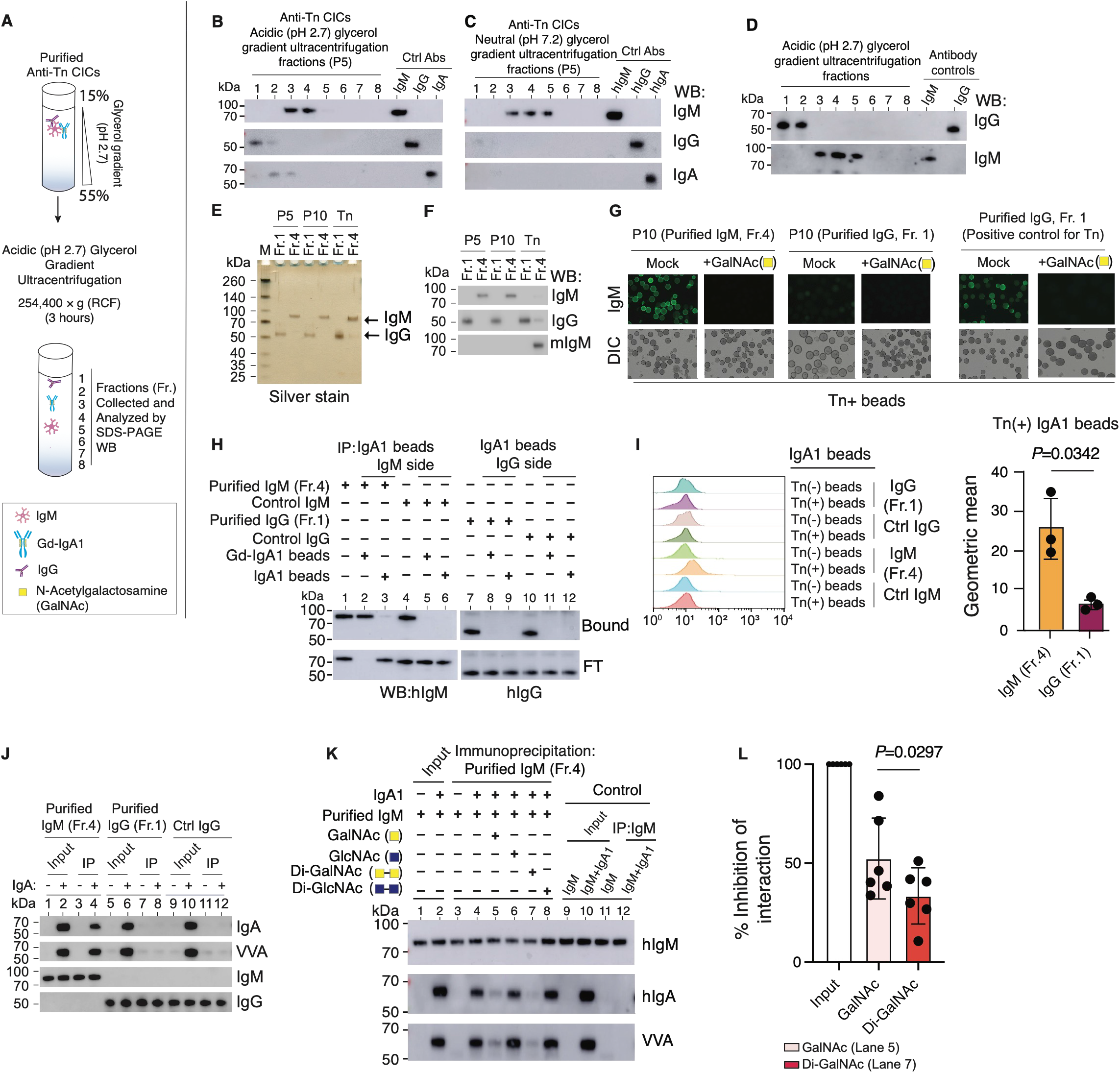
IgM, but not IgG within anti-Tn CICs, directly interacts with Gd-IgA1. **(A)** Schematic of IgM and IgG purification from anti-Tn CICs using acidic glycerol gradient centrifugation**. (B** and **C)** Purified anti-Tn CICs treated with an acidic condition (low pH) as shown in B or a neutral condition as shown in C (top), followed by glycerol gradient ultracentrifugation as defined in A. Collected fractions resolved on SDS-PAGE and Western blotted, probed, right. n=3. **(D)** Similar to Fig. 2B, two known anti-Tn antibodies (mouse IgM, ReBaGs6; human IgG, Remab6 in-house (50)) processed and analyzed by SDS-PAGE-WB, probed, right. n=3. **(E** and **F)** Glycerol gradient centrifugation (fr. 1, IgG) and (fr. 4, IgM) from two IgAN patients’ anti-Tn CICs as processed in Fig. 2B and anti-Tn antibodies (Tn), control, as in Fig. 2D analyzed by SDS-PAGE-silver staining and further confirmed by SDS-PAGE-WB as in Fig. 2F, probed, right. **(G)** Immunofluorescent study with Tn(+) matrix beads using purified IgM (fr. 4 from Fig. 2E) on the left panel, n=3, and purified IgG (fr. 1 from Fig. 2E) on right panel, n=2. Purified IgG (Tn, fr. 1 from Fig. 2E) used as a positive control. For inhibition, GalNAc was used. **(H)** Purified IgM or IgG from IgAN as in Fig. 2E incubated with either Gd-IgA1 or IgA1 beads, generated and validated based on *Cosmc*KO and WT Dakiki (See **fig. S2**), and immunoprecipitated. Both bound and flow through (FT) analyzed by SDS-PAGE-WB, bottom, n=2 (C3 and P10; Cmix and Pmix samples analyzed). Lanes 1, 4, 7, and 10 serve as input. (**I**) Flow cytometry analysis of the WT and Gd-IgA1 conjugated beads was performed. Isotype human IgM or IgG were used as controls; (Pmix, P12, P11; Cmix, C6, and C3 samples) were analyzed. Geometric mean intensity of IgM (Fr.4) and IgG (Fr.1) plotted on graph (right). **(J)** Purified total IgA from the FT after 2^nd^ round immunodepletion on a Tn(+) matrix resin (see **fig. S3**) mixed with either purified IgM or IgG from IgAN (P5) as in Fig. 2E, and immunoprecipitated with either anti-human IgM or anti-human IgG beads. Bound fractions analyzed by WB, probed, right. Isotype IgG (control). All immunoblots show one of the representative images from three IgAN (P5, P10, Pmix), and healthy control (Cmix) experiments. **(K)** Purified IgM from IgAN (P5) as shown in Fig. 2E pretreated with or without indicated glycomimetics, and mixed with purified total IgA used in Fig. 2J, and immunoprecipitated with goat anti-human IgM beads. Bound materials analyzed on SDS-PAGE-WB probed (right). Isotype control IgM, a negative control for pull down. Blot images show representative images of purified IgM from three IgAN (P5, P10, Pmix) and two HC (C3, Cmix), n=5. (**L**) Quantification of **K** (IgA) blot, bar graph indicates the percentage of inhibition of interaction by GalNAc (lane 5), or Di-GalNAc (lane 7) by measuring mock-treated IgA band intensity (lane 4) with ImageJ. Error bars represent ± SD of six replicates (n=6). P=0.0297, paired student’s *t*-test.

Next, we purified IgA1 from anti-Tn CICs obtained from both healthy controls and IgAN patients and explored the nature of the Tn antigen on IgA1 from both sources. For this purpose, we further purified IgA1 using fr. 2 (**Fig. 2B**, bottom) from acidic glycerol gradient centrifugation with the aid of human anti-IgA beads. We analyzed the purified samples using SDS-PAGE-silver stain, which demonstrates purification to homogeneity (**fig. S1A**). Furthermore, we confirmed IgA purification by SDS-PAGE-WB probing for IgA (**fig. S1B**) and found that IgA1 from both healthy and IgAN patients contains the Tn antigen, as evidenced by staining with VVA; IgA1 obtained from human cultured Dakiki cells (WT) and *Cosmc*KO cells (*C1GALT1C1*-KO) (34) served as negative and positive controls for VVA staining, respectively (**fig. S1B**, bottom). Next, we asked whether there are significant differences in Tn antigen expression in the HR of IgA1 between healthy controls and IgAN patients. For this, we analyzed IgA1, purified from anti-Tn CICs, using SDS-PAGE-LB and quantified VVA staining relative to IgA staining (**fig. S1B**). The results demonstrate that there are no significant differences of Tn antigen present on IgA1 in CICs from both healthy and IgAN patients (**fig. S1C**), which is consistent with our prior work showing no differences in the Tn antigen expression on IgA1 between healthy and IgAN patients serum (17). The finding that there is no significant difference in Tn antigen on IgA1 HR between healthy and IgAN patients, which is in contrast with previous work (51, 52), could have major implications towards our understanding of IgAN pathogenesis.

Using these purified antibodies, we investigated the binding nature of IgM and IgG with Tn(+) matrix beads. IgM purified from the CICs binds to the Tn(+) matrix (**Fig. 2G**, upper left panel), and its binding is inhibited by GalNAc (**Fig. 2G**, upper right panel). In parallel with this experiment, using the same amount of purified IgG (fr. 1, **Fig. 2E**) and Tn(+) matrix beads, we found that IgG purified from the CICs does not bind to the Tn(+) matrix (**Fig. 2G**, top, left). As a positive control, we used a known, recombinant chimeric anti-Tn IgG mAb treated in the same way as the IgG derived from the CICs (**Fig. 2D**, fr. 1), which does bind to the Tn(+) matrix (**Fig. 2G**, top, right). These results demonstrate that the binding activity of IgG is not affected by exposure to acidic glycerol gradient purification procedure. Together, these data suggest that purified IgM, but not purified IgG, from anti-Tn CICs binds to the Tn antigen.

To gain deeper insight into the nature of the interaction among purified IgM or IgG obtained from the purified anti-Tn CICs (fr. 4 and 1, respectively, **Fig. 2E**) to Gd-IgA1, first we generated and validated the interactions of microbeads-conjugated with an intact Gd-IgA1, produced from *Cosmc*-KO Dakiki cells, and beads conjugated with control IgA1 beads from WT Dakiki cells (**fig. S2**). Using these preparations, we performed immunoprecipitation experiments with either purified IgM and IgG from **Fig. 2E**; the bound and flow through (FT) materials from both samples were analyzed by SDS-PAGE-WB. The Gd-IgA1 beads immunoprecipitated a significant amount of IgM (**Fig. 2H**, left panel, lane 2), but not the control IgA1 beads (**Fig. 2H**, left panel, lane 3). Neither Gd-IgA1 nor IgA1 beads immunoprecipitated the control irrelevant IgM (**Fig. 2H**, left panel, lanes 5 and 6). In parallel, we also investigated whether purified IgG from the immune CICs (fr. 1, **Fig. 2E**) interacts with Gd-IgA1 beads and found that neither Gd-IgA1 nor IgA1 beads immunoprecipitated any IgG (**Fig. 2H**, right panel, lanes 8-9, and lanes 11-12). Consistent with the pull-down experiments, we also found IgM, but not IgG, interacts specifically with Gd-IgA1 beads, in flow cytometry analysis (**Fig. 2I**, quantification, right). This further suggests that IgM in the CICs is the main component that associates with Gd-IgA1.

Importantly, human serum contains a significant amount of Gd-IgA1 that is not associated within the anti-Tn CICs. We purified that population of IgA1 and used it in interaction studies with similar amount of purified IgM or IgG (fr. 4 and 1, respectively, **Fig. 2E**). To address whether purified IgM and/or IgG bind to free, serum-derived Gd-IgA1 not associated with the CICs, which could possibly be a different but somehow non-antigenic glycoform, present in circulation with IgAN, we isolated total purified IgA1 from serum with IgAN after the sequential immunodepletion of anti-Tn CICs using the Tn(+) matrix resin. This avoids the potential cross contamination from anti-Tn CICs in the IgA1 purification process (**fig. S3A-C**, lane 4 and 5; 2nd-FT). Isolated total purified IgA1 from the 2nd round of immunodepleted serum was mixed with either purified IgM or IgG derived from the CICs from **Fig. 2E**, and immunoprecipitated using either anti-IgM or anti-IgG beads. The results demonstrate that IgM immunoprecipitates serum-derived free Gd-IgA1 (lane 4), but IgG does not (lane 8) (**Fig. 2J**). These results suggest that free, serum-derived Gd-IgA1 is equivalently able to bind anti-Tn IgM. Thus, the concentration of anti-Tn IgM in the serum is likely to be the limiting factor critical for the steady state level of the anti-Tn CICs formation. These results further indicate that IgM within anti-Tn CICs, but not IgG, directly interacts with an intact Gd-IgA1. These findings demonstrate that anti-Tn IgM is the autoantibody that directly binds with Gd-IgA1 to form CICs, which contrasts with suggestions that IgG is the predominant autoantibody against Gd-IgA1 (13, 21, 53, 54).

### Gd-IgA1-IgG CICs, independent of IgM, are not detectable in IgAN patient serum

The Tn(+) matrix-based purification approach of anti-Tn CICs from IgAN serum sample does not completely exclude the possibility of other potential complexes of IgA1 CICs that may be captured by this approach. For example, we reasoned that potential CICs with very low affinity to asialo-BSM or with saturated binding sites may be less likely to be purified by this approach. To explore such hypothetical CICs, we designed a plan as outlined (**fig. S4A**). Accordingly, we prepared the flow through or unbound materials from asialo-BSM affinity purification step for CICs, which we have shown does efficiently remove anti-Tn CICs from IgAN serum (**fig. S3A**-**C,** lane 5). We then used such flow through materials to investigate the possibility of unbound Gd-IgA1-containing CICs. For this, first we purified total IgA by affinity capture; this was resolved on SDS-PAGE and stained with Coomassie (**fig. S4B**). We removed IgM from total purified IgA by glycerol gradient centrifugation under a low pH condition and obtained purified IgA and IgG in fr. 1 and 2 free of IgM (**fig. S4C**). Then, we tested the possibility of interactions between IgA1 and IgG, by immunoprecipitation using fr. 1 and 2 with anti-IgG beads and analyzed both bound and unbound fractions by SDS-PAGE-WB (**fig. S4D**). The results demonstrate that the pull-down of IgG did not co-precipitate Gd-IgA1. These results indicate there are no other detectable IgG and Gd-IgA1 complexes. In parallel, we also analyzed total purified IgG from the flow through materials obtained after asialo-BSM immunodepletion procedure, as in **fig. S3**, and found there is no detectable IgA1 (**fig. S5A**-**C,** lane ID-serum). Taken together, our results demonstrate that there are no detectable IgM-independent circulating Gd-IgA1-IgG immune complexes. This result suggests that in the sera of IgAN patients, there are no independent predominant Gd-IgA1-IgG CICs apart from IgM, as defined in **Fig. 1**.

### Glycomimetics based on GalNAc inhibit the formation of the anti-Tn CICs *in vitro*

Previously, we generated a novel glycomimetic compound, Diα-methylGalNAc (Di-GalNAc), that inhibits anti-Tn CICs binding to a glycopeptide microarray containing glycopeptides expressing the Tn antigen (34). Here, we used a biochemical approach to specifically test whether Di-GalNAc is effective in inhibiting the interaction between purified IgM and Gd-IgA1. For this, we analyzed IgM immunoprecipitated material obtained after incubating purified IgM, Gd-IgA1, and Di-GalNAc using SDS-PAGE-WB and probing for Gd-IgA1. The results revealed that the purified IgM directly interacts with the Gd-IgA1 (**Fig. 2K**, lane 4), and its interaction is inhibited by the treatment with GalNAc, or Di-GalNAc (**Fig. 2K**, lanes 5 and 7), but not by controls substances GlcNAc or DiαmethylGlcNAc (Di-GlcNAc) (**Fig. 2K**, lanes 6 and 8). Control IgM did not immunoprecipitate any Gd-IgA1 (**Fig. 2K**, lane 12). We also quantified blots from **Fig. 2K**, which indicate that the treatment with Di-GalNAc shows greater inhibition than that exhibited by GalNAc (**Fig. 2L**), suggesting clustered Tn-antigen could serve as a better inhibitor of anti-Tn IgM and Gd-IgA1.

### Purified IgM from anti-Tn CICs stimulates the proliferation of HRMCs

Many prior studies reported that immune complexes from IgAN patients containing Gd-IgA1 bind and induce HRMCs proliferation (34, 37, 55, 56). Thus, we directly tested whether any individual component or mixture of them purified from IgAN serum-derived CICs can bind and stimulate mesangial cell proliferation. To address this question, first we cultured HRMCs and stained with individual IgM, IgG, and IgA1 purified from anti-Tn CICs isolated from IgAN serum (**Fig. 2E**, and **fig. S1**). The results demonstrate that the purified IgM is the only component that binds to HRMCs (**Fig. 3A-C**).

**Fig. 3.**
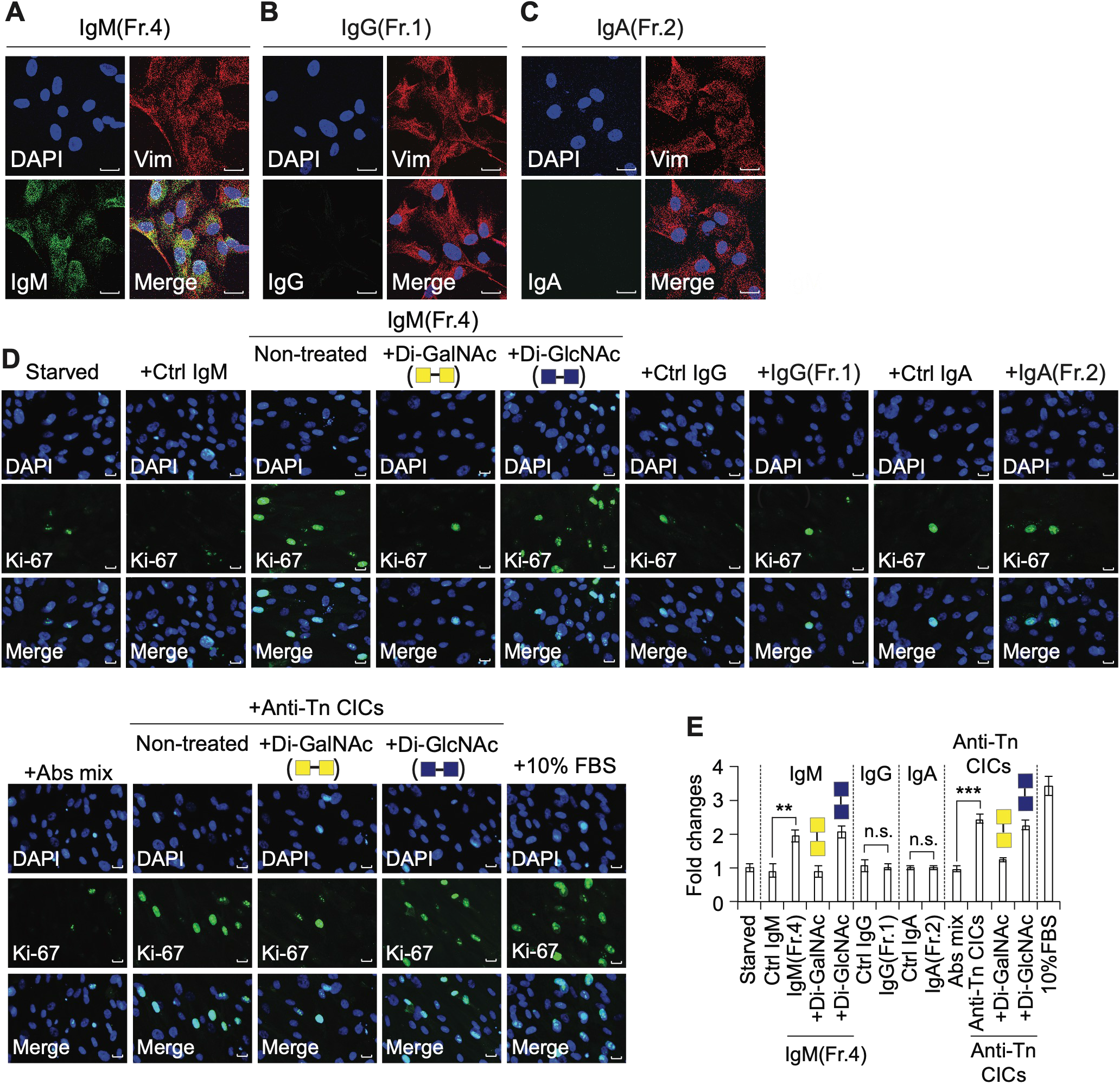
Purified IgM from anti-Tn CICs binds to HRMCs and induces cell proliferation. (A-C) HRMCs co-stained with DAPI (blue), Vimentin (red), and purified IgM (Green) **(A)**, purified IgG **(B)**, and purified IgA **(C)** from anti-Tn CICs of IgAN (P5). Purified IgM and IgG from Fig. 2E, and purified IgA from **fig. S1** from three IgAN (P5, P10, Pmix) used in this assay (n=3). Isotype control mixture (human IgM, IgG, IgA, mouse IgG) used as a negative control. **(D** and **E)** HRMCs proliferative assay and inhibition of the proliferation using glycomimetic compound of Tn antigen. Purified IgM, IgG, IgA, or anti-Tn CICs pretreated with Di-GalNAc, or control Di-GlcNAc prior to exogenous addition onto HRMCs. Ki-67 (green), and DAPI (blue) used for staining. Ki-67 positive cells (green) counted, and fold changes of Ki-67 positivity normalized to starved cells, plotted. Isotype controls and 10% FBS used as controls. This assay performed with three biological replicates of IgAN (P5, P10, Pmix), and bar graph shows a representative (Pmix) example. Error bars represent triplicates obtained from three different areas of each well (n=3). **, P<0.01, ***, P<0.001, and n.s., not significant, student’s *t*-test. Scale bars in all images, 20 μm.

Next, we tested whether purified individual antibodies from anti-Tn CICs can induce proliferation of HRMCs. We treated HRMCs with each purified individual immunoglobulin with or without Di-GalNAc pretreatment prior to addition to HRMCs. The results demonstrate that the purified IgM is the only component able to induce HRMC proliferation in a Tn-antigen-dependent manner, as mitogenesis is blocked by Di-GalNAc, whereas neither IgG nor IgA1 have any effects (**Fig. 3D**). Interestingly, purified anti-Tn IgM stimulation was inhibited by Di-GalNAc pretreatment, similar to that observed using intact anti-Tn CICs (**Fig. 3D**) and further quantified (**Fig. 3E**).

### Mesangial cells express cryptic Tn/Sialyl-Tn antigens, which bind to CICs

The above results suggest that HRMCs express some level of Tn antigen on their surfaces. This could be an important insight, as little is known mechanistically about the molecular nature of CIC deposition in the glomerular mesangium in the kidneys of IgAN patients. We purified the anti-Tn IgM from CICs to homogeneity as in **Fig. 2E** and used the antibody and control IgM to stain HRMCs with or without GalNAc. Purified IgM specifically binds to HRMCs consistent with **Fig. 3A**; notably, such binding is inhibited by GalNAc (**Fig. 4A**, **4B**). We therefore predicted that HRMCs express a cryptic level of Tn antigen, which would be sufficient to be detectably bound by the anti-Tn IgM. We tested this hypothesis by staining the cells with *Vicia villosa* agglutinin (VVA), which also shows strong binding to the Tn antigen (57). Interestingly, VVA binds to HRMCs, and binding is inhibited by GalNAc (**Fig. 4C**), indicating that VVA binding to HRMCs is GalNAc-specific (**Fig. 4B-C**).

**Fig. 4.**
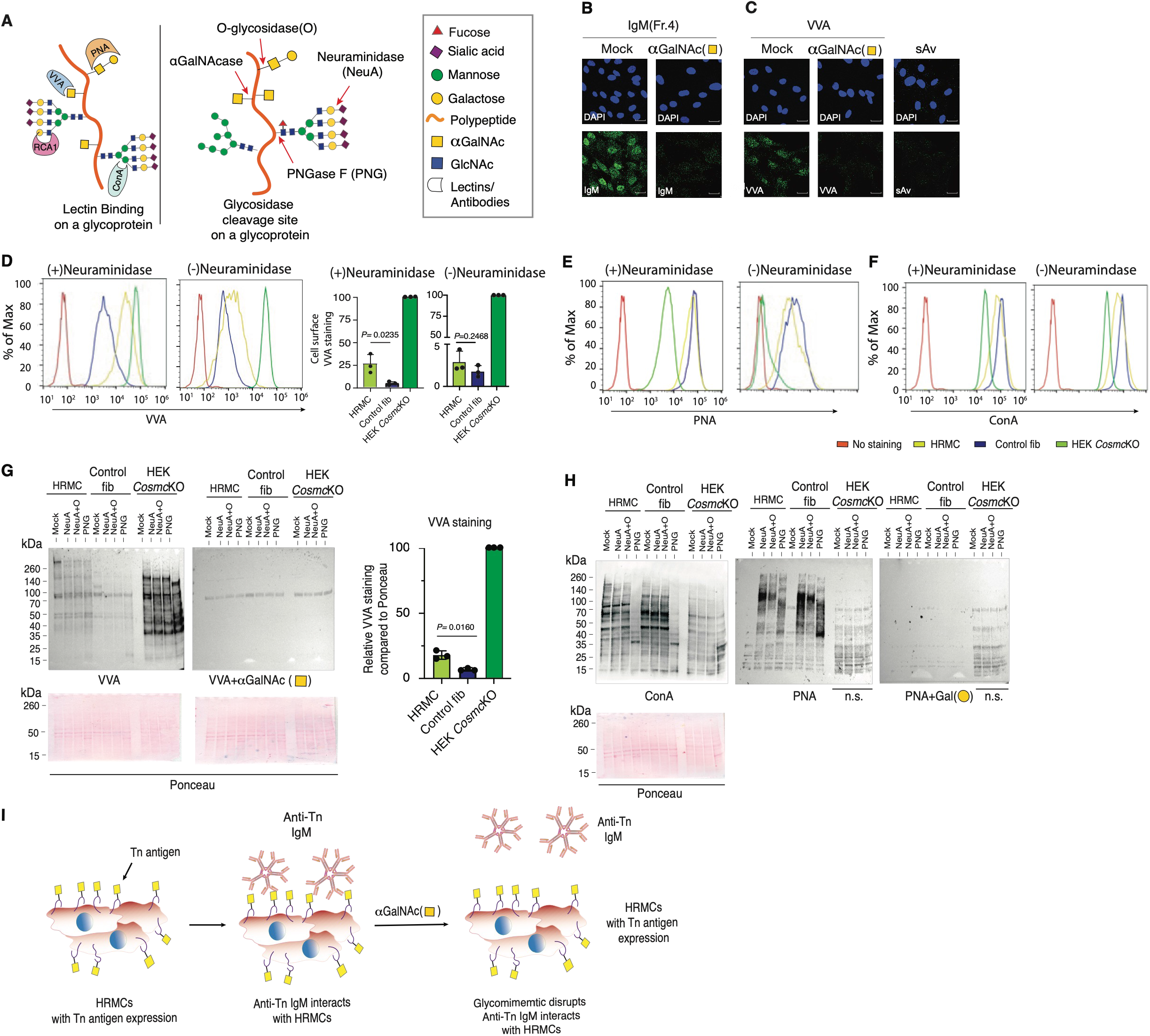
Purified IgM from anti-Tn CICs binds to HRMCs in a Tn-antigen-dependent manner. **(A)** Schematic representation of some of the lectins binding to glycan structures and specific cleavage site of glycosidases on a glycoprotein shown (arrow, site of the glycan release). Monosaccharides symbol (right). **(B)** Purified IgM isolated from anti-Tn CICs of IgAN (P5, Fig. 2E) used for HRMC staining with or without GalNAc (n=2). **(C)** VVA lectin staining for HRMC with or without GalNAc. Detection reagent (AF488-streptavidin) alone used as a control. One of the three areas of study is shown. (**D-F**) Characterization of cell surface glycans. Cultured HRMC, fibroblast, and HEK *Cosmc*KO cells treated with or without neuraminidase stained with VVA (panel **D**, quantification right, n=3, each with 3 replicates), PNA (panel **E**), and ConA (panel **F**), analyzed using flow cytometry analysis. n=3. (**G** and **H**) Characterization of glycans on whole-cell extract. Lysates from HRMC and others as indicated (top) treated with neuraminidase (NeuA, removes sialic acid), NeuA and O-glycosidase (NeuA+O, removes non-sialylated T-antigen), PNGase-F (PNG, removes N-glycans), or untreated (Mock) resolved on SDS-PAGE and probed with lectin blot as shown, bottom. GalNAc inhibits VVA staining. ConA binds to many high mannose-, hybrid- and complex-type N-glycans. Galactose inhibits PNA staining. Ponceau staining shows loading control. PNA and PNA+Gal membranes stripped and reprobed using VVA+GalNAc and VVA membrane, respectively (n=3). **G** (Bar graph), relative quantification of **G** blot (left, VVA staining) compared to Ponceau. Total HRMC, control fibroblast, HEK *Cosmc*KO signal (all four lanes of each cell lines included) used for quantification (n=3). (**I**) Model showing HRMCs expressing Tn antigen and anti-Tn IgM binds in a Tn antigen-dependent manner. Scale bar, 20 μm.

Next, we analyzed the cell surface expression profile of Tn antigen on HRMCs. As the Tn antigen may also be modified by sialic acid to form the sialyl-Tn antigen, we treated cells with neuraminidase to potentially expose additional Tn antigen. For these studies, we used normal HRMCs, normal human fibroblast, and HEK *Cosmc*KO cells, which abundantly express the Tn antigen; cells were treated them with or without neuraminidase to remove sialic acid, and stained with VVA, PNA, which binds extended core 1 O-glycan, and ConA, which binds N-glycans containing mannose (**Fig. 4A**), followed by flow cytometry analysis. Our analysis demonstrated significant binding of VVA staining to neuraminidase-treated HRMC compared to human fibroblasts, with HEK *Cosmc*KO serving as a positive control for VVA binding; while in the case of neuraminidase untreated samples, we did not observe significant differences in binding (**Fig. 4D**) and quantifications (**Fig. 4D**, right). We also analyze the extended O-glycans expression profile as well as N-glycosylation profile using PNA (**Fig. 4E**) and ConA (**Fig. 4F**) respectively; the results indicate that both lectins bind well to the cells and normal O-glycans recognized by PNA and N-glycans recognized by ConA are both present. Furthermore, in parallel with flow cytometry analysis, we also prepared whole cell lysates from HRMCs along with other controls and processed them with glycosidase prior to resolving the samples on SDS-PAGE-LB, which were probed by binding to VVA with or without hapten GalNAc included. The results demonstrate that HRMCs cells express significantly high levels of Tn antigen compared to fibroblast cell lysates, the signal intensities of the bands from HRMCs cell lysates are resistant to Neuraminidase+O-glycosidase (which removes the Gal from core 1 but not the Tn antigen), and inhibited by GalNAc but not with GlcNAc, suggesting specificity to Tn antigen (**Fig. 4G**, quantification of VVA staining on different cells, right). Similarly, we analyzed the expression profile of N-glycosylation (**Fig. 4H**, ConA) as well as extended O-glycans (**Fig. 4H**, PNA) and PNA+Gal (Gal inhibits PNA binding, control for PNA staining). The results indicate that many glycoproteins contain N-glycans recognized by ConA and many contain extended O-glycans recognized by PNA. Furthermore, we also tested for the possibility of reduced availability of UDP-Gal in the secretory pathway, which could result from UDP-Gal transporter issue, that may result in incomplete galactosylation leading to Tn antigen expression. For this, we stained cells by Western blot using the plant lectin RCA-I, which binds terminal β-linked galactose residues on N-glycans of glycoproteins and compared HRMC to control fibroblast. The results indicate no apparent abnormalities in galactosylation of glycoproteins (**fig. S6A,B**) suggesting changes in Tn-antigen expression on HRMCs are specific and lead to cryptic expression of the Tn antigen (**Fig. 4I)**.

To further confirm Tn antigen expression on HRMCs, we used αGalNAcase (which removes GalNAc from glycoproteins, **fig. S7A**) to treat whole cell lysates prepared from HRMCs and many other control cell lines. We first treated whole cell lysates with neuraminidase followed by αGalNAcase treatment. Treated samples were analyzed by SDS-PAGE-LB; we observed that reduced specific signal in VVA staining on HRMC upon treatment with αGalNAcase compared to control fibroblast and other cell lines (**fig. S7B**). As a positive control for specificity for αGalNAcase, we observed significant decrease in VVA staining on HEK *Cosmc*KO and Dakiki *Cosmc*KO cell lines, both cells generate Tn antigen (**fig. S7B**). We also analyzed PNA staining for normal extended O-glycans on those αGalNAcase treated sample, our results show no apparent differences (**fig. S7C**).

We also analyzed Tn-antigen expression on HRMCs cells using a Tn-glycoproteomics approach which we previously developed for enrichment of glycoproteins containing the Tn antigen (58). The results indicate that there are many glycoproteins expressing the Tn antigen. Many identified Tn(+)-glycoproteins are involved in cell proliferation, such as Insulin-like growth factor 2, growth/differentiation factor 11, fibronectin, Transferrin receptor protein 1, CD44, Dystroglycan, Frizzled-2 etc. (see Data Availability section, **fig. S8-10**). Gene-ontology clustering of Tn(+)-glycoproteins shows several key biological processes involved, including tissue development, and cell differentiation, and molecular functions like growth factor binding and integrin binding (**fig. S8-10**). These results suggest that the presence of Tn antigen occurs on several important proliferation pathway and thus, the data are consistent with the evidence that the Tn antigen is expressed in HRMC and serves as a docking site for anti-Tn IgM and also for the anti-Tn IgM within CICs.

Mechanistically, one possibility for Tn antigen expression on mesangial cells is reduced T-synthase activity, which could result from a dysfunctional Cosmc chaperone for T-synthase (28, 29, 32, 59). To explore this, first we measured T-synthase activity utilizing whole cell lysates from cultured HRMCs, control fibroblast, and HEK *Cosmc*KO cells and measured the T-synthase activity as defined (60). Our result showed there are no significant differences in T-synthase activity between HRMCs and control fibroblast; *Cosmc*KO cell lysates serve as a negative control (**fig. S11A**). Second, we analyzed Cosmc and T-synthase expression level on these lysates utilizing SDS-PAGE-Western Blotting (WB) and probed for Cosmc and T-synthase; the WB results indicate there are no apparent difference in Cosmc and T-synthase expression (**fig. S11B**), including quantification of Cosmc expression (**fig. S11C**). Third, we also analyzed whole cell lysates from HRMCs, HEK, and HEK *Cosmc*KO cells for T-synthase activity as well as T-synthase and Cosmc expression using SDS-PAGE-WB. We found that HRMC compared to HEK cells had significantly high activity which parallels T-synthase and Cosmc protein expression suggesting no obvious defective T-synthase activity (**fig. S11D, E**). Thus, the mechanism of cryptic Tn expression in HRMCs is not due to apparent defects in generation of either T-synthase or Cosmc.

## Discussion

The role of CICs containing Gd-IgA1 and their deposition in glomerular mesangium in IgAN pathogenesis has been studied for decades (13, 21, 25, 34, 61, 62). However, the nature of CICs and the major autoantibodies against Gd-IgA1 and how they deposit into the glomerular mesangium have not been clearly defined. Here we further characterized patient-derived serum CICs for their identity, assembly, and characteristics of glomerular deposition. The results demonstrate that Gd-IgA1, IgM, and IgG are together within CICs, and that IgM, but not IgG, is the major anti-Tn pathogenic antibody that directly interacts with Gd-IgA1. We also discovered that HRMCs express cryptic Tn antigens, both at the surface and in the nucleus, which serve as the specific binding sites for the IgM antibody component of anti-Tn CICs. IgM can specifically bind to the surfaces of HRMCs and induce their proliferation in a Tn antigen-dependent manner. Collectively, these findings provide important insights into anti-Tn CICs and their implications for IgAN pathogenesis, and the diagnostic and potential treatment options for IgAN.

Our approach to identifying and purifying anti-Tn antibodies from human serum involved the use of a Tn-rich conjugate, notably asialo-BSM (53% Tn antigen with 3% core1 structure) (63), a Tn(+) matrix with repetitive Tn antigens resembling the hinge region of Gd-IgA1. The asialo-BSM conjugated to beads allows for the direct purification of anti-Tn CICs containing Gd-IgA1 (34). These CICs can be dissociated with Di-GalNAc, which mimics the Tn antigen, releasing Gd-IgA1 from the IgM-IgG complex. Furthermore, using acidic glycerol gradient ultracentrifugation methodology, we dissociated CICs by low pH and separated IgM, Gd-IgA1, and IgG to homogeneity. We also prepared Gd-IgA1 produced from *Cosmc*KO Dakiki cells, which completely lack Cosmc (*C1GALT1C1*) and as a result also lack T-synthase activity, leading to Gd-IgA1 expressing Tn antigen and devoid of galactose in O-glycans of its hinge region (34). Using these purified materials, we found that the anti-Tn IgM is the key autoantibody that directly interacts with Gd-IgA1, and also binds to Tn antigen on HRMCs in a GalNAc dependent manner. We observed that the staining pattern of anti-Tn IgM on HRMCs appears to be both surface and nuclear localized (**Fig. 4B**). This is interesting, as there are common observations that in many autoimmune diseases, autoantibodies can be observed to bind to cell nuclei (64, 65). IgM binding to HRMC may have huge implications to IgAN pathogenesis and other biological processes, as Tn-containing antigens are present in nuclei as has been proposed by others (66), and there is growing evidence for the potential of O-GalNAc-transferases and other enzymes involved in O-glycan biosynthesis to be active in the nucleus (67–69). Establishing the importance of anti-Tn IgM and its interaction with Tn antigen-containing proteins at the cell surface and perhaps with intracellular antigens of mesangial cells has great potential to shed additional light on the pathogenesis of IgA nephropathy.

It has been widely accepted that IgAN is characterized by mesangial cell deposition of IgA1 with IgG and/or IgM (2, 21, 70). Historically, however, studies have mainly focused on the possible role of IgG within Gd-IgA1-IgG complexes in IgAN pathogenesis (54, 71), whereas the role of IgM in immune complexes has not been explored in detail (72, 73). We were led to the identification of anti-Tn IgM using a broad-based approach, in which we sought to identify any type of antibodies in human serum that recognize the Tn antigen, as presented in the asialo-BSM conjugate, and therefore might recognize the hinge region of Gd-IgA1 (21). We reasoned that anti-Tn antibodies in serum would be in either free form and/or in complex with Gd-IgA1. This approach was successful and allowed us to purify anti-Tn CICs in which we found that the predominant anti-Tn antibody was IgM, which is consistent with our other recent study (34). This is not completely unexpected, as there are many studies reporting the presence of IgM in mesangial deposits in biopsy samples IgAN patients (44, 72–77). In published studies, IgM deposition in the kidney exhibits a significant association with glomerular crescent, mesangial hypercellularity, tubular atrophy, and segmental sclerosis (75). Interestingly, we observed that within the purified CICs, some antigens might not be fully accessible, as we observed that Gd-IgA1 within such complexes is only highly exposed to detecting antibody upon dissociation of complexes with the hapten GalNAc. Thus, such buried epitopes of antibodies might be a common feature that may hinder ready access of epitopes depending on the nature of the samples and antibodies used for detection.

Our optimized Asialo-BSM beads approach effectively purifies specific, albeit heterogeneous, predominant anti-Tn CICs from IgAN patients’ sera. We have demonstrated the specificity of this approach through a series of biochemical methods. In one scenario, a possibility is that if we have purified IgM or IgG antibodies against other glycan structures present on Asialo-BSM, then there would be partial pull down by Gd-IgA1 for IgM or IgG antibodies. Our experiment shows Gd-IgA1, but not WT IgA1, pulls down all IgM (**Fig. 2H**, Lanes **2** and **3**); in parallel experiments there is no pull down of IgG by Gd-IgA1 (**Fig. 2H**, Lanes **8** and **9**). These findings suggest two important conclusions: one is that all IgM that we have purified is against the Tn antigen of IgA1 (Gd-IgA1) and the other is that there is no anti-Tn IgG that interacts with Gd-IgA1, so there is no bias towards IgM, which one can imagine, since both IgG and IgM were independently tested for their potential binding characteristic with Gd-IgA1. On the other hand, assuming there are high-affinity anti-Tn IgG antibodies in human serum that are only specific to Tn-containing IgA1 (Gd-IgA1), not with the Tn antigen of Asialo-BSM, in such a scenario, all of the IgG-IgA1 complexes should be in the flow-through. Therefore, we have systematically characterized the flow-through materials from Asialo-BSM captured serum, specifically searching for IgG and IgA1 complexes using either IgA pull down and looking for IgG bound materials, or vice versa using SDS-PAGE-WB. Our results clearly demonstrate that there were no detectable levels of such IgG-IgA1 complexes (as demonstrated in **fig. S4 (D)** and **S5 (C)**) suggesting that the only complexes that we observed in our analysis were anti-Tn CICs which contain Gd-IgA1, IgM, and IgG antibodies (**Fig. 1E** and **F**).

While there is general agreement that Gd-IgA1 is frequently increased in IgA nephropathy, the relevance of such an increase to disease severity and progression is increasingly questionable (78–81). Although, it is reasonable to hypothesize that anti-Tn antibodies are produced against Tn antigen present within Gd-IgA1, the origin of antibodies to the Tn antigen has been unclear. While it might be imagined that such antibodies might arise in response to the Gd-IgA1 itself, it is important to note that many pathogens, including microbial and parasitic, as well as insect-derived materials, commonly express Tn antigen in their glycoconjugates (42, 82–85). For example, recent studies also demonstrate that GalNAc is the major component of a capsular polysaccharide in common *Staphylococcus aureus* (86). In this regard we previously reported that individuals infected with the protozoan parasite *Cryptosporidium parvum*, which expresses mucins with the Tn antigen, have significant levels of anti-Tn antibodies (42). The common expression of GalNAc in pathogens and induction of anti-Tn antibodies is consistent with evidence that natural IgM antibodies are produced as the first line of defense during infection (87). IgM antibodies against glycan structures provide broader specificity as they may cross-react with multiple pathogens expressing GalNAc-containing glycoconjugates (88). Infections such as upper respiratory tract, coincide with clinical presentation of macroscopic hematuria in IgAN patients (89, 90). IgAN has also been broadly considered dysregulation of the mucosa-associated lymphoid tissue (MALT), which is widely distributed throughout the respiratory, digestive, and other similar lymphoid tissues, which play critical role in the first line of immune defense by eliminating microbial pathogens (13). A link between IgAN and the MALT has been recognized for many decades, particularly gut associated lymphoid tissue (GALT) “mucosa kidney axis”, which has a role in elevating production of IgA to control mucosal invasion by microbiomes (13, 91). Additionally, dysbiosis of gut microbiota has also been reported in IgAN (13, 92, 93). IgAN patients exhibit elevated serum IgA and Gd-IgA1, perhaps reflecting chronic infection leading to dysregulated mucosal immunity (14, 17, 34, 94). Collectively, in our evolving model of IgAN pathogenesis (**Fig. 5**), we propose that elevated levels of anti-Tn IgM antibodies together with Gd-IgA1 can be produced by dysregulated mucosal immune system against Tn antigen expressed by infectious organisms. Increased Gd-IgA1 and anti-Tn IgM in serum assemble into the observed, megadalton-sized heterogenous CICs containing anti-Tn IgM and Gd-IgA1, along with IgG and complement C3, which we identified in our prior studies on the isolated CICs specifically from IgAN patients but was absent in healthy control CICs (34). We do not yet know the mechanism of complement C3 association with the components of anti-Tn CICs, but it is likely directly linked to antibodies (91).

**Fig. 5.**
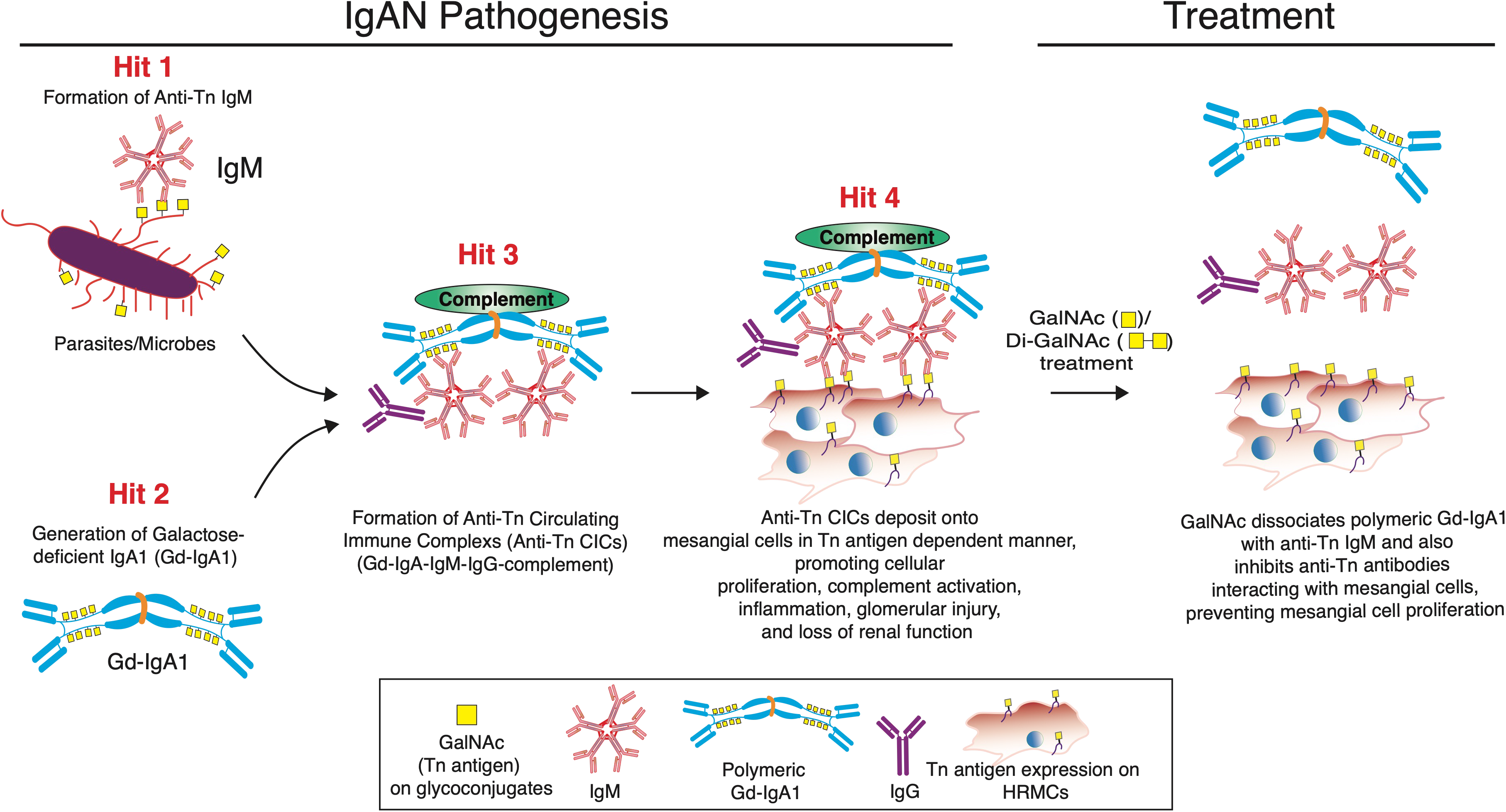
Evolving model of IgAN pathogenesis. Continuous exposure to Tn antigens by diverse sources, particularly microbial and parasitic infections throughout childhood and beyond, produces anti-Tn IgM probably through dysregulation of mucosal immune system, particularly gut (Hit 1). Such chronic infection also results in elevated levels of Gd-IgA1 production (Hit 2). These lead to the formation of several megadalton-sized anti-Tn CICs (Hit 3) which interact with Tn antigen expressed in the human renal mesangial cells, depositing there, promoting cellular proliferation, inflammation, and complement activation (Hit 4), ultimately leading to loss of renal function. Glycomimetic compounds that mimic the Tn antigen both dissociate existing CICs as well as inhibit interaction with HRMCs, inhibiting HRMCs proliferation.

The origin of Gd-IgA1 is not well understood. There are suggestions that it may arise due to defects in galactosylation in B cells associated with altered expression of either Cosmc *COSMC (C1GALT1C1)* or *T-SYNTHASE (C1GALT1)* (32, 95, 96). Our recent work on germline loss-of-function variant of *C1GALT1C1* in *COSMC*-CDG patients in which Cosmc chaperone expression and T-synthase enzyme activity are remarkably reduced, revealed that the patients presented increased levels of Gd-IgA1, accompanied by acute kidney injury (AKI) (32). This may be related to observations that patients with atypical hemolytic uremic syndrome have mutations in *C1GALT1C1* (97), and that variants of the T-synthase gene *C1GALT1* have been associated with IgA nephropathy (98, 99). But the Gd-IgA1 could also arise as a result of incomplete galactosylation in B cells producing elevated levels of a single, major glycoprotein, perhaps similar to the incomplete galactosylation of N-glycans of IgG (100). Clearly, Gd-IgA1 is present in healthy controls and likely elevated in patients with IgA nephropathy, perhaps as a consequence of elevations of total IgA1. In any case, there remain many unanswered questions as to the overall origin of Gd-IgA1 and its importance in IgAN pathogenesis.

The precise mechanisms of deposition of CICs within the mesangium in IgA nephropathy are not well known, and various hypotheses for this have been put forward, including physical entrapment (101), binding to specific receptors, e.g., transferrin receptor/mesangial IgA1 receptor (CD71), and interactions with Fc receptors (102). Our studies indicate, however, direct binding of CICs to mesangial cells via the anti-Tn IgM within the immune complexes. We observed direct binding of purified anti-Tn IgM to HRMCs, consistent with our prior studies showing GalNAc-dependent binding of CICs to HRMCs (34). This type of interaction is measurable, directly inhibitable by the hapten GalNAc, but not by isomeric GlcNAc, and involves the surface expressed Tn-containing glycoproteins, which include a wide variety of glycoproteins.

The expression of cryptic levels of Tn antigen on the surface of HRMCs is interesting. The presence of the Tn antigen is directly visualized by both binding to the purified IgM from within the CICs, and the staining with VVA (**Fig. 4**). To confirm these findings we conducted glycoproteomic analyses for the presence of Tn antigen, using a standard Tn glycoproteomics strategy (58). We found that many different glycoproteins express the antigen, as might be expected from such a general pathway of O-glycosylation (**fig. S8-10**). We speculate that these glycoproteins function as cell surface receptors, exhibiting a low level of cryptic Tn antigen expression, but also express normal O-glycans. This level of Tn antigen expression could be sufficient for binding and clustering by anti-Tn IgM antibodies to multiple receptors and other molecules, leading to their activation resulting in cell proliferation, complement activation, and inflammation, ultimately resulting in renal failure over time.

With regard to the cryptic expression of Tn antigen in HRMCs, we do not observe any significant differences of T-synthase activity as well as T-synthase and Cosmc protein expression on HRMCs compared to similar control fibroblast. Other enzymes, as measured for their products by other lectins, appear to be normal except the expression of Tn antigen. Thus, the Tn antigen expression on HRMCs is unusual and unexpected. It is possible that some other defects in the secretory pathway such as trafficking, mislocalization, and reduced access to the substrate could lead to cryptic Tn antigen expression. It is also possible that mutation within the mucin type O-glycosylation pathway specific to mesangial cells in IgAN patients could generate Tn antigen on their glycoconjugates which could provide anti-Tn IgM binding sites.

Due to the extensive biochemical nature of our work on the characterization of anti-Tn CIC assembly and their potential role in IgAN pathogenesis, using this modest cohort of IgAN patients and their serum samples, we were unable to expand this work to a larger cohort of IgAN patients. Therefore, it is not clear at this point whether our findings presented here represent true universal features of the CICs found in IgAN patients or are limited to a small cohort of the patients studied here. Future work will be expanded to a large cohort of IgAN patients towards understanding IgAN pathogenesis.

Lastly, the observation that the CICs from IgAN patients can be readily dissociated with GalNAc-related compounds, suggest the potential direction for drug development. Consistent with our prior study, the Tn antigen-based glycomimetics (GalNAc and Di-GalNAc) dissociate anti-Tn CICs to Gd-IgA1 and IgM-IgG, and also prevent the interaction of IgM to Gd-IgA1 (**Fig. 2**). Our results show that Di-GalNAc is more efficient than the GalNAc suggesting that clustered Tn antigen could be a more effective Tn antigen-based glycomimetic drug. Furthermore, these glycomimetic compounds have the additional benefit of being able to block the proliferation of HRMCs induced by the anti-Tn IgM (**Fig. 3D** and **E**), suggesting that the glycomimetic treatment might reduce the deposition of these CICs in the kidney mesangial cells. Taken together, our findings of the anti-Tn IgM that specifically recognize the Tn antigen within Gd-IgA1, leading to the generation of immune complexes, and the ability of hapten to dissociate such complexes and block their mitogenic activity toward mesangial cells, suggest several positive directions for potential therapeutics for treating this chronic disease.

## Materials and Methods

### Serum collection

Sera from IgAN patients (biopsy-proven, completely deidentified) were collected at Emory Clinic (under Emory University Institutional Review Board (IRB) approved protocol, IRB00008410) (34). Similarly, sera from healthy controls were collected at BIDMC Hospital, (BIDMC IRB approved protocol, 2016P000008) (34). Briefly, collected blood samples were kept at room temperature (RT) for 1 hour, followed by centrifugation at RT (2,000 rpm, 10 min). Supernatants were collected, aliquoted, and stored at −80°C for future use. The information of the blood donors is listed in **Table 1** (34).

**Table 1.** General information on patients and healthy controls.

|  | **#** | **Age at collection** | **Sex** |
|---|---|---|---|
| **Healthy Controls** | C1 | 48 | M |
|  | C2 | 30 | M |
|  | C3 | 28 | M |
|  | C4 | 55 | M |
|  | C5 | 23 | M |
|  | C6 | 24 | F |
|  | C7 | 30 | F |
|  | C8 | 27 | F |
|  | C9 | 58 | F |
|  | C10 | 53 | F |
|  | Cmix (C1-C10) |  |  |
|  | **#** | **Age at collection** | **Sex** |
| **IgAN patients** | P1 | 37 | M |
|  | P2 | 64 | M |
|  | P3 | 41 | M |
|  | P4 | 49 | F |
|  | P5 | 58 | F |
|  | P6 | 47 | F |
|  | P7 | 50 | F |
|  | P8 | 62 | M |
|  | P9 | 22 | M |
|  | P10 | 54 | M |
|  | Pmix (P1-P10) |  |  |

### Purification of anti-Tn CICs

We purified anti-Tn antibodies from both IgAN patient and control human serum, using Tn(+) matrix, as described previously (34). Briefly, asialo-BSM beads were prepared by desialylating ∼2 mL of coupled BSM resins (∼50% slurry in PBS) with 25 mU of neuraminidase (Cat#10269611001, Roche) following the manufacturer’s protocol. In an ideal scenario of sufficient serum, we used ∼1mL of a 50% slurry of Tn(+) matrix beads for 50 mL of human sera in this purification process. We mixed the beads with the serum and incubated at 4°C ∼10 rpm, overnight. Beads were washed six times with 5 mL of chilled 1 M NaCl. Bound materials were eluted using 5 mL of chilled 0.1 M glycine-NaOH, pH 10.5, and the eluants were immediately neutralized with chilled glycine-HCl. The eluted materials were dialyzed and concentrated for experimental use.

### Preparation of BN-APAGE and analysis of anti-Tn CICs

BN-APAGE system was used as described (34, 48). Briefly, ∼0.1 μg of anti-Tn CICs was resolved using BN-APAGE system for ∼18 hour (15-20 V, ∼2mA). Purified anti-Tn CICs were pretreated with 100 mM of GalNAc, GlcNAc, or mock prepared in 1x PBS for 2 h at 4°C (10 rpm) prior to the addition of 10 μL of goat anti-human IgA (α chain) agarose beads (50% slurry in PBS), or goat anti-human IgG (Fc specific) agarose beads. After 2 hours incubation at 4°C (10 rpm), unbound fractions were collected by pelleting beads at 850x g for 30 sec and analyzed by Western blot (WB) on both BN-APAGE and SDS-PAGE as needed. Bound materials were washed twice with 100 μL of cold PBS, and eluted by 0.1 M Glycine-HCl (pH 2.7), neutralized, and further analyzed using SDS-PAGE-WB as described in “Western and lectin blots”.

### Western and lectin blots

Purified anti-Tn CICs (∼0.1 μg) from human serum were resolved on SDS-PAGE and stained with either silver or transferred onto activated PVDF membrane (Cat#IPVH00010, EMD Millipore, wet-transfer, 40 V, 2 hours). Membrane was washed with 1XTBST (50 mM Tris-HCl, pH 7.4, 150 mM NaCl, and 0.05% Tween-20), and blocked with 5% (w/vol) skim milk (Cat#C701K28, EMD Millipore) in 1xTBST for 1 hour at RT. Followed by incubating the membrane with HRP-labeled secondary (Goat anti-human IgM (μ chain) (Cat#5220-0328, KPL), goat anti-human IgG (H+L) (Cat#109-005-003, Jackson ImmunoResearch Laboratories, Inc.), or goat anti-human IgA (α chain) (Cat#5220-0360, KPL)) antibodies at 1:10,000 dilution in 1xTBST-containing 5% milk for 1 h at RT. For lectin blot, the membrane (PVDF) was blocked with 5% (w/vol) BSA (Cat#BP1600-1, Fraction V, Fisher BioReagents^TM^) in 1xTBST for 1h at RT, and incubated with biotinylated VVA (Cat#B-1235-2, Vector Laboratories, diluted to 0.5 μg/mL) in 1xTBST containing 0.5% BSA for 1 h. HRP-labeled streptavidin (Cat#SA-5014, Vector Laboratories) at a 1:10,000 dilution (0.5% BSA in 1xTBST) was used for detection. Using SuperSignal^TM^ West Pico Chemiluminescent Substrate (Cat#34578, Thermo Scientific) on the autoradiography films (Cat#1141J52, HyBlot CL^®^, Thomas Scientific), or an Amersham^TM^ Imager 600 (GE Healthcare Life Sciences), signals were detected. For control antibodies (isotype), we mixed human antibodies-IgM (Cat#31146, used ∼0.1 μg), IgG (Cat#31154, used ∼0.01 μg), and IgA (Cat#31148, ∼0.01 μg) from Invitrogen.

### Immunoprecipitation of anti-Tn CICs

Purified anti-Tn CICs (∼0.5 μg) were incubated for 2 hours with 20 μL (50% slurry in chilled 1xPBS) of goat anti-human IgM (μ chain) agarose beads (Cat#A9935, Sigma) at 4°C (10 rpm). Bound materials were washed 2x with chilled 1xPBS and eluted with 0.1 M glycine-HCl (pH 2.7) and neutralized immediately and analyzed by SDS-PAGE-WB as described in “Western and lectin blots”.

### Glycerol gradient centrifugation: Purification of IgM, IgG, and IgA from anti-Tn CICs

Using Tn(+) matrix beads purified anti-Tn CICs (∼10-50 μg, stored at −80°C) from human serum were used for the purpose of further purification of IgM and IgG to homogeneity. In parallel, ReBaGs6 (a murine recombinant anti-Tn IgM) and Remab6 (a chimeric recombinant anti-Tn human IgG) mixture was also used as a control. First, purified anti-Tn CICs were pretreated with chilled 0.1 M glycine-HCl (pH 2.7). For controls, purified anti-Tn CICs were dissolved in PBS at neutral pH. We layered 150 μL of the preparation onto a chilled 10.5-ml glycerol gradient (15– 55% glycerol prepared in 150 mM NaCl, 0.1 M glycine-HCl, pH 2.7). Density gradient centrifugation was performed using a SW41 Ti rotor (Beckman Coulter) at 39,000 rpm for 3 hours at 4°C. Fractions (500 μL) were collected and immediately neutralized to pH 7.2 by 25 μL of 1 M Tris-HCl (pH 8.6), and stored at 4°C. In parallel, glycerol gradient ultracentrifugation in neutral condition (pH 7.2) was also carried out. Dot blots were performed from each fraction for all immunoglobulins for their distribution across the fractions, and confirmed by SDS-PAGE-WB for the respective antibodies. Mostly, fr. 1 was further purified for IgG using 20 μL of protein A (agarose) beads (50% slurry in PBS) (Cat#11719408001, Millipore Sigma) to remove potential IgA1 contamination. Purified materials, including fractions 4 or 6 for IgM were analyzed by SDS-PAGE and silver staining to confirm the purity to homogeneity. For purification of IgA, fr. 2 was further purified with 20 μL (50% slurry in PBS) of goat anti-human IgA (α chain) agarose beads (Cat#A2691, Sigma) and analyzed by silver staining and western and lectin blots.

### Immunofluorescence of Tn(+) matrix beads

Tn(+) or control matrix beads (5 μL) were incubated with either purified IgG from fr. 1 or IgM from fr. 4 or 6 (1 μg/mL in PBS) for 1 hour on ice purified from healthy and IgAN patients. 2x washed beads with 1 mL of chilled 1 M NaCl was incubated with Alexa Fluor^®^ 488-goat anti-human IgM (μ chain) (Cat#A-21215), or goat anti-human IgG (H+L) (Cat#A-11013) from Thermo Fisher Scientific (1:400 dilution in PBS) for 1 hour on ice in the dark. The beads were washed 2x with chilled 1 mL of PBS, and analyzed (AMG EVOS FL digital inverted microscope, Fisher Scientific, x100 magnification). For positive controls, fr. 1 (Remab6, human IgG) or fr. 4 (ReBaGs6, mouse IgM) from control samples were used to confirm anti-Tn binding activity with Alexa Fluor^®^ 488-goat anti-human, or goat anti-mouse IgM (Cat#A21042, Thermo Fisher Scientific) at 1:400 dilution in PBS. Isotype human IgM, human IgG, or mouse IgM (Cat#0101-01, Southern Biotech) diluted to 1 μg/mL in PBS were used as controls. For the inhibition experiment, fr. 4 or 6 from 3 healthy donors and 3 IgAN patients, or fr. 1 or 4 of each recombinant anti-Tn antibodies, were preincubated with 20 mM α-methylGalNAc (Cat#sc-222088, Santa Cruz) in PBS for 30 min on ice prior to immunofluorescence.

### Gd-IgA1 beads preparation and immunoprecipitation experiments

Gd-IgA1 or IgA1 (∼50 µg each) purified from *Cosmc* KO or WT Dakiki cell lines were conjugated to 5 x 10^6^ microbeads (Polybead^®^ carboxylate 6.0 micron microspheres) as described previously (34). For quality control, beads were stained with FITC-labeled mouse anti-human IgA1 (Cat#B3506B4, Southern Biotech, diluted at 1:400 in PBS), or VVA (Cat#FL-1231-2, Vector Laboratories, diluted at 1:1,000 in PBS) and analyzed on a flow cytometer (FACSCalibur^TM^, Becton Dickinson).

For immunoprecipitation experiment (IP), 5 μL of the beads (50% slurry in PBS) was mixed with either purified IgM or IgG (∼0.05 μg) for 1 hour at 4°C (10 rpm). Beads were pelleted 4,500 rpm, supernatant (Unbound materials) were collected, and the pelleted beads were washed 2x with chilled 1 mL of 1 M NaCl, and bound materials were eluted by 0.1 M glycine-HCl, pH 2.7, neutralized and resolved on SDS-PAGE-WB probed with appropriate antibodies. For flow cytometry experiments, beads incubated with purified IgM or IgG were further incubated with Alexa Fluor^®^ 488-goat anti-human IgM (μ chain), or goat anti-human IgG (H+L) at 1:400 dilution in PBS for 1 hour on ice. After washing the beads twice with 1 ml of cold PBS, the beads were resuspended in 500 µl of chilled PBS, and analyzed by flow cytometry.

### Total IgA purification from the Tn(+) matrix-flow through serum

Human IgAN patient serum (P3) (500 μL) was incubated with 50 μL of Tn(+) matrix beads overnight at 4°C (10 rpm). Beads were pelleted at 500 x g, 30 sec, and supernatant was collected (1^st^ round). After two rounds of such sequential immunodepletion of anti-Tn CICs from serum, supernatant was collected (2nd round FT). Both 1st and 2nd rounds of Tn(+) matrix-bound materials were eluted as described in “Purification of anti-Tn CICs*”*. Both ∼500 μL of 1st and 2nd round FT were used to purify total IgA using 100μL (50% slurry in PBS) of goat anti-human IgA (α chain) agarose beads for 2 hours 4°C (10 rpm). After pelleting the beads at 850 x g for 30 sec at 4°C, the beads were washed 3x with 1 mL of chilled PBS. The preparation of the beads was eluted by 0.1 M glycine-HCl, pH 2.7, and neutralized 500 μL (final total volume). Buffer exchange was carried out utilizing Amicon^®^ Ultra-0.5 Centrifugal Filters (Cat#UFC501096, 10K NMWL, Millipore Sigma), to chilled 1xPBS (500 μL, total volume), and purified total IgA from P3 was obtained and used for further binding assay. Purified IgA (∼0.1μg) from each material was analyzed on SDS-PAGE-WB probed with IgA, and VVA as described in *“*Western and lectin blots*”*.

### Immunoprecipitation (IP) experiment with native human IgA from IgAN patient

Purified IgM or IgG (∼0.05 μg of each) were incubated with purified total human IgA (P3, ∼0.25μg) for 1 hour at 4°C (10 rpm) prior to addition of 10μL of goat anti-human IgM (μ chain) agarose beads (Cat#A9935, Sigma), or goat anti-human IgG (Fc specific) agarose beads (Cat#A3316, Sigma) (50% slurry in 1xPBS). After 2 hours of incubation, the beads were pelleted at 850 x g for 30 sec and the bound materials were washed 2x with 500 μL of chilled 1x PBS, and eluted by boiling the beads for 10 min with 1x SDS-PAGE sample buffer (Laemmli formulation), and further analyzed by SDS-PAGE immunoblots with indicated reagents.

For glycomimetic inhibition experiments, purified IgM (∼0.05 μg) was incubated with purified total human IgA (P3, ∼0.25 μg) in the presence of 20 mM α-methylGalNAc (GalNAc), α-methylGlcNAc (GlcNAc) (Cat#M0257, Sigma), Diα-methylGalNAc (Di-GalNAc), or Diα-methylGlcNAc (Di-GlcNAc), respectively, generated previously (34)) for 1hour at 4°C (10 rpm) prior to addition of 10 μL (50 % slurry in PBS) of goat anti-human IgM (μ chain) agarose beads. After 2 hours incubation at 4°C, the bound materials were washed 2x with 500 μL of chilled PBS, and the beads were pelleted at 850 x g for 30 sec. The bound materials were eluted by boiling the beads with 1x SDS-PAGE sample buffer (Laemmli formulation) and further analyzed by SDS-PAGE immunoblots with indicated reagents. The band intensity of human IgA1 was quantified by Image J software to determine % of inhibition.

### Confocal microscopy

Human renal mesangial cells (HRMCs, Cat#4200, ScienCell) were cultured and Immunofluorescent study was conducted as described previously (34). Briefly, 1 x 10^5^ cells were seeded on poly-L-lysine (Cat#0403, 2 μg/cm^2^, ScienCell) coated circle cover glasses (Cat#633029, 12 mm, Thickness 0.13-0.17 mm, Carolina) in 24-well plate overnight, and the cells were fixed with 4% PFA (Cat#50-980-487, Fisher Scientific) containing 0.05% Triton-X-100 in 1xPBS for 20 min at 4°C. Cells were then blocked with 5% (vol/vol) goat serum (Cat#16210064, Thermo Fisher Scientific) in 1x PBS for 1 hour at 4°C, followed by incubation with purified antibodies of interests (1 μg/mL, IgM, IgG or IgA), or anti-Tn CICs (1 μg/mL), and anti-Vimentin antibody (V9, mouse IgG, sc-6260, Santa Cruz, 1:400 dilution) in 1x PBS overnight at 4°C. Cells were washed 3x with chilled 1x PBS, and incubated with Alexa Fluor^®^ 488-goat anti-human IgM, anti-human IgG (H+L), or FITC-labeled mouse anti-human IgA1, and Alexa Fluor^®^ 633-goat anti-mouse IgG (Cat#A21052, Thermo Fisher Scientific) at 1:400 dilution in PBS for 1 hour at 4°C in the dark. For detection of anti-Tn CICs binding to cells, Alexa Fluor^®^ 488-goat anti-human IgM at 1:400 dilution in PBS was used. Cells were stained with DAPI (Cat#9542, Sigma, diluted to 0.1 μM) for nuclear in PBS for 10 min at RT, and analyzed by confocal microscope (Zeiss Axioimager Z1, x630 magnification). Each antibody and anti-Tn CICs from three healthy controls (C3, C6, and pooled C1-C10; Cmix) and three IgAN (P5, P10, and pooled P1-P10; Pmix) were used in this experiment. For controls, isotype human IgM, IgG, and IgA (1 μg/mL, each), or mouse IgG (Cat#0107-01, Southern Biotech, diluted to 0.5 μg/ml) in PBS were mixed and used. For inhibition assay, purified IgM from IgAN patient serum (1 μg/mL, P5, and P10), or biotinylated *Vicia villosa* agglutinin (VVA, diluted at 1:1,000) in 1xPBS was pretreated with 20 mM GalNAc for 30 min on ice. Alexa Fluor^®^ 488-streptavidin (Cat#S32354, Thermo Fisher Scientific, diluted at 1:400 in 1xPBS) was used for VVA detection. All images were taken in three different areas in 24-well plate. Scale bars represent 20 μm.

### Cell proliferation assay using HRMCs with purified antibodies

Cell proliferation assay was performed as described previously (34). Briefly, cells were starved in Mesangial cell media (MCM) with 0.5% FBS and 0.05x MsCGS for 24 hour at 37°C prior to stimulation. Cells were stimulated with purified antibodies of interests (IgM, IgG, or IgA, 50 ng/100 μL/well) for 24 hours at 37°C incubator. Cells were fixed, washed and then blocked as described in “confocal microscopy”. Cells were incubated with anti-Ki-67 antibody (SP6, rabbit IgG, Cat#CRM325B, Biocare Medical, diluted to 1:50) in 1x PBS for 1 hour at 4°C followed by 3x washing with chilled PBS, and incubated with Alexa Fluor^®^ 488-goat anti-rabbit IgG (Cat#A27034, Thermo Fisher Scientific) at 1:400 in 1xPBS for 1 hour at 4°C in the dark. Cells were washed 3x with chilled 1xPBS, and stained with DAPI (diluted to 0.1 μM) in 1xPBS for 10 min at RT, and analyzed using a microscope (AMG EVOS FL digital inverted microscope, Fisher Scientific, x400 magnification). For controls, anti-Tn CICs, or isotype IgM, IgG, or IgA (50 ng/100 μL/well, each) were used in this assay. Inhibition experiments were carried out using purified antibodies which were preincubated with 50 mM Di-GalNAc or Di-GlcNAc in 1xPBS for 30 min at RT prior to stimulation. Purified antibodies from three IgAN (P5, P10, and pooled P1-P10; Pmix) were used in this experiment. All images were taken in three different areas in 96-well plate, and Ki-67 positive cells were counted.

### Cell lysates preparation, T-synthase activity, and Western blotting

HEK and *Cosmc*KO HEK cells (a gift from Dr. Henrik Clausen’s Lab (University of Copenhagen) (103)) were cultured. HRMCs (catalog no. 4200, ScienCell) were also cultured, as described in the company’s protocol. Cultured cells were lysed, and their lysate preparation was followed by T-synthase activity as described (60) and WB for Cosmc and T-synthase was performed as described previously (32). VVA lectin blot analysis with or without 100mM GalNAc, and GlcNAc was performed as described (32).

### Glycoproteomics analysis of HRMC cells

Cultured HRMCs were lysed, and enriched for Tn antigen using VVA lectin conjugated beads before proceeding for glycoproteomics analysis as previously described (58). LC-MS/MS analysis was performed at MS1 scan ranges of 350-2000 (low mass range) and 800-2000 (high mass range) as described previously (58). Raw files from both runs were searched against the human proteome database downloaded from UniProt, using Byonic (Protein Metrics). Results were searched against decoy sequences for all human proteins, with a MS tolerance of 15 ppm, and MS2 tolerance of 25 ppm. Modifications for carbamidomethylation of cysteine, oxidation of Methionine and deamidation of Asparagine were searched as common modifications. Rare modifications of O-glycans, using the Byonic mammalian O-glycan list, were searched as Serine and Threonine with up to two modifications per peptide. The output peptide data from both runs were combined. The peptide list was filtered further for quality based on the parameters of |log prob| > 2, Score > 100, Delta Score > 10, Delta Mod Score > 5. The peptide list was further filtered for only those peptides which contain the Tn antigen (i.e. HexNAc(1) on Serine or Threonine). The list of unique proteins was identified from the filtered Tn antigen peptide list and Gene-Ontology (GO) clustering was performed with DAVID (104, 105) (https://davidbioinformatics.nih.gov/) (version DAVID 2025 (March 2026)). Level 3 outputs for GO terms for Biological Process (BP3), Molecular Functions (MF3), and Cellular Component (CC3) were exported as csv files from DAVID. These were then used to generate gene enrichment bubble plots using R (code available at https://github.com/thencfg/code-for-aryal-cic-hrmc) using ggplot2 for the visualization.

### α-GalNAcase Treatment

For the α-GalNAcase (P0734, NEB) treatments, 3 x 10^6 cells were harvested, lysed, and total lysate concentrations were determined through the BCA assay. ∼27 μg of total lysate were treated with neuraminidase (3 μL) or neuraminidase and α-GalNAcase (9 μL) in a total reaction volume of 130 μL containing 10% Glycobuffer 1. Reactions were incubated at 37°C overnight. 32.5 μL of 4X sample buffer was added to each reaction prior to boiling for 10 minutes. ∼5 μg of total protein (30 μL reaction + sample buffer) was loaded into each lane for SDS gel electrophoresis and Western blotting.

### Glycoenzyme treatments

All cells were cultured in 6-well plates without poly-L-lysine coating. 3 x 10^6 cells were harvested, lysed, and total lysate concentrations were determined using the BCA assay. ∼25 μg of total lysate was denatured in 1x glycodenature buffer (final) and heated for 10 minutes at 100°C following the manufacturer’s protocols (NEB). Reactions were placed on ice for 5 min prior to centrifuging at 500 x g for 1 min. 8 μL of a master mix containing 50% 10X glycobuffer 2 and 10X NP-40 were added to each reaction. 2 μL of Neuraminidase, O-glycosidase, and PNGase-F were added to each of the reactions, depending on their treatment conditions, totaling a reaction volume of 40 uL containing glycobuffer 2 and NP-40. Reactions were gently mixed and incubated overnight at 37°C. 15 μL of 4X sample buffer was added to each reaction prior to heating for 10 min at 100°C. ∼8 μg of total protein (17 μL reaction + sample buffer) was loaded into each lane for SDS gel electrophoresis and Western blotting. Some of the lectin blots were stripped and reprobed. VVA and VVA+GalNAc blots were stripped and reprobed with PNA+Gal and PNA, respectively. 100mM GalNAc, and 200 mM Galactose was used for inhibition. RCAI, 0.5 μg/ml with or without 100mM Galactose was used similar to other lectin blot procedure. Image J software was used for quantification of the signal. Ponceau images are squeezed to smaller size (top-bottom) to cover the whole image.

### Flow cytometry analysis of HRMC

Flow cytometry analysis was performed as described (32). Briefly, all cells were cultured without poly-Lysine coating ∼1.5×10^5^ cells/experiment were used, and samples were treated with or without Neuraminidase. Followed by incubation with biotinylated lectins (0.5 μg/ml). For detection, streptavidin-AlexaFluor 647 (1:500, 1.8mg/ml) was used. See **fig. 12** for flow cytometry gating strategies.

### Interaction study of the purified IgG with purified Gd-IgA1 not associated to anti-Tn CICs

Total purified IgA (1 μg or 0.1 μg) from total serum or flow through serum (ID-serum, Tn(+) matrix immunodepleted) obtained after 2nd round of immunodepletion was performed as described above. Purified IgA was analyzed by SDS-PAGE-CBB, or Western blot. Using similar approach used in acidic glycerol gradient centrifugation as described in Purification of IgM and IgG from anti-Tn CICs, we purified IgA to homogeneity. 10 μg of total purified IgA (specifically IgG and IgA) was separated from IgM. IgA and IgG (50 μL of each) from fr. 1 and 2 (∼1 μg in total) were mixed with 10 μL (50% slurry in PBS) of goat anti-human IgG (Fc specific) agarose beads for 2 hours at 4°C (10 rpm). The bound materials were washed 2x with 500 μL of chilled PBS and eluted by 0.1 M glycine-HCl (pH 2.7) to the beads, and further analyzed by SDS-PAGE-WB. Isotype human IgA was used as a negative control (∼1 μg). Beads alone is goat anti-human IgG. HPR-labeled goat anti-human IgG was used to detect human IgG.

Total IgG was purified using 50 μL of goat anti-human IgG (Fc specific) agarose (50% slurry in 1xPBS) from 5 μL of total serum or 2^nd^ round FT serum (ID-serum) for 2 hours at 4°C (10 rpm). Total IgM was purified with 50 μL of goat anti-human IgM (μ chain specific) agarose (50% slurry in PBS) from 50 μL of total serum or 2^nd^ round FT serum (ID-serum) for 2 hours at 4°C (10 rpm). The bound materials were eluted by 0.1 M glycine-HCl (pH 2.7). Each purified IgG or IgM was analyzed by SDS-PAGE with CBB, or Western blot. Serum with IgAN (P5, P10, or Pmix) was used for this assay.

## Data availability

The glycoproteomics LC-MS/MS data along with the Byonic search output files are provided in the Harvard Dataverse repository <insert link once uploaded>. The code for the visualization of the DAVID outputs are provided in the GitHub repository, https://github.com/thencfg/code-for-aryal-cic-hrmc. Data presented in the manuscript are available without restriction.

## Acknowledgements

We thank Suttipong Suttapitugsakul for generating glycoproteomics data, Arlene B. Chapman for providing clinical IgAN serum samples, and Sandra Cummings for helpful discussions and resource management. We thank all members of the Cummings laboratory for constructive discussions.

## Author contributions

R.D.C. and R.P.A. conceived the project; R.P.A. designed the experiments; R.P.A. wrote the manuscript and Y.M. contributed to the writing and some data analysis; R.D.C. reviewed and edited the manuscript; C.B. and R.P.A. further characterized HRMC glycosylation status using lectin blots, flow cytometry, and glycosidases, analyzed the data, and contributed to the writing. J.H.M. proofread and contributed to the analysis of some data; L.P. and A.Y.M. analyzed the glycoproteomics data and contributed to the writing of this section; E.L.C. supervised and was responsible for generating dimeric glycomimetic compounds; All authors reviewed and approved the manuscript for submission; R.D.C. provided funding.

## Supplementary Figure legends

**fig. S1.**
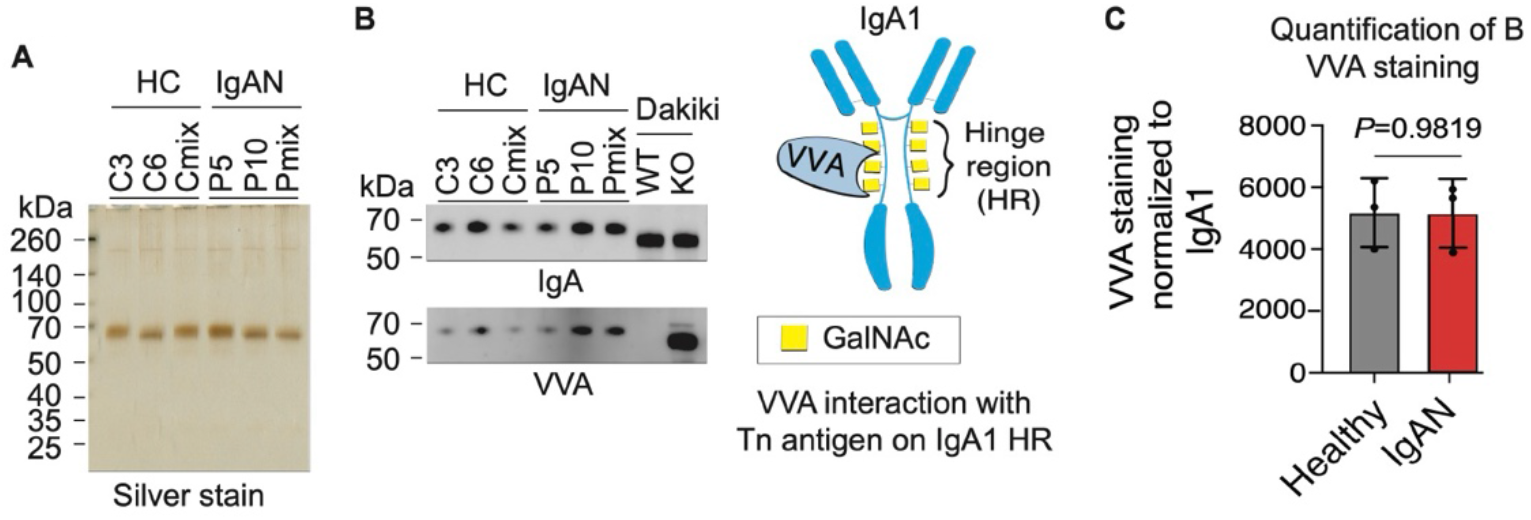
Purification and characterization of Gd-IgA1 from anti-Tn CICs. (**A**) Total IgA was purified with anti-human IgA beads from fr. 2 obtained from acidic glycerol gradient ultracentrifugation performed on anti-Tn CICs as in Fig. 2B, and analyzed by silver staining, or (**B**) resolved on SDS-PAGE WB and lectin blots probed as indicated. Purified Gd-IgA1 produced from *Cosmc*KO and IgA1 from WT Dakiki cell lines were used as IgA1 and Gd-IgA1 positive controls. Healthy controls-C3, C6, and Cmix; IgAN-P5, P10, and Pmix replicates were used for purification of Gd-IgA1. At right, a model showing VVA lectin interacting with Gd-IgA1. (**C**) Quantification of VVA staining relative to IgA from B. Healthy (C3, C6, and Cmix) and IgAN (P5, P10, and Pmix) was quantified using ImageJ.

**fig. S2.**
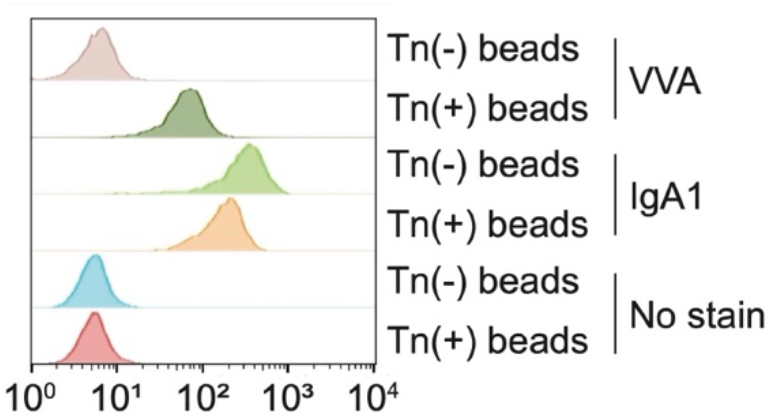
Generation and characterization of Gd-IgA1 beads. Purified Gd-IgA1 or IgA1 produced in *Cosmc*KO or WT Dakiki cell lines, respectively, were covalently conjugated to microbeads. The binding profiles were analyzed on a flow cytometer using FITC-labeled goat anti-human IgA1, or VVA staining. n=2

**fig. S3.**
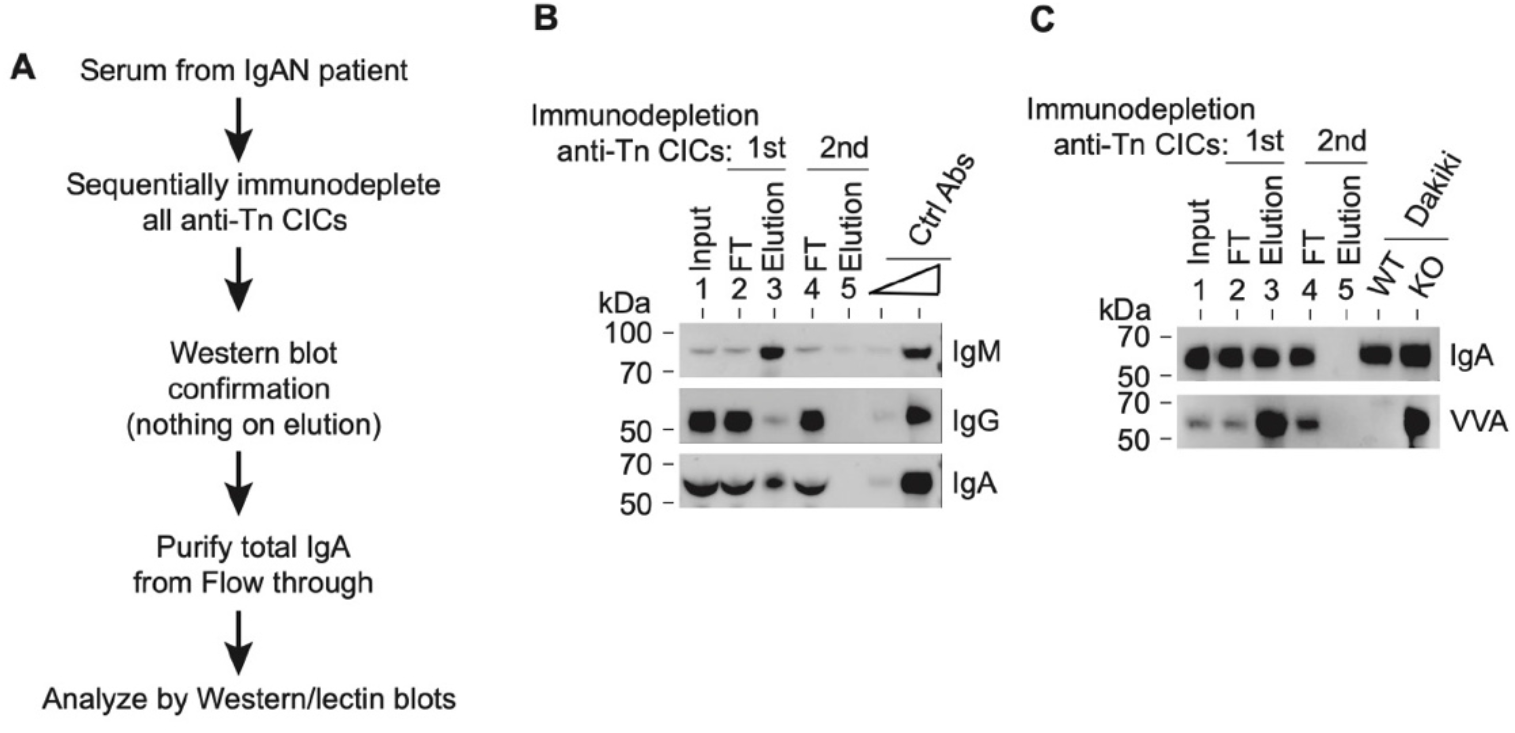
Purification of total IgA from efficiently Asialo-BSM-immunodepleted serum. **(A)** Schematic to purify serum IgA, excluding IgA1 from anti-Tn CICs. Total serum from IgAN (P3) was sequentially immunodepleted using Tn(+) matrix to remove all anti-Tn CICs. Flow through (FT, 2^nd^ round) was used for IgA purification. **(B)** The sequentially-purified materials were analyzed by SDS-PAGE-WB. One of the representative examples, n=2. **(C)** Purified IgA from materials 1-5 as in **fig. S3B** was analyzed by Western and lectin blots (one time), probed on the right. Isotype controls, and Gd-IgA1 or IgA1 from *Cosmc*KO or WT Dakiki cell lines, respectively were used as controls. One of the representative examples, n=2.

**fig. S4.**
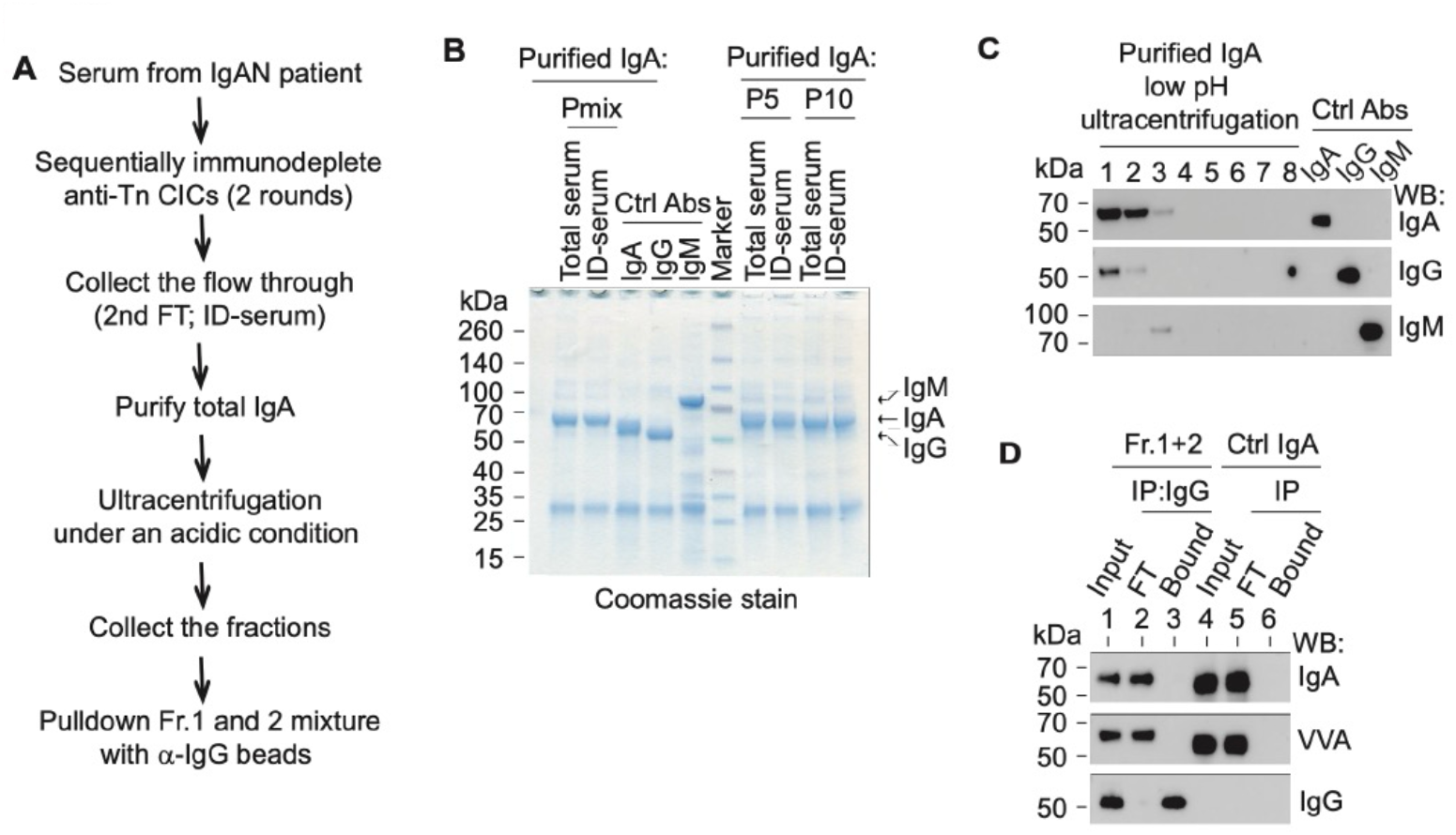
Purification and characterization of total IgA from efficiently Asialo-BSM-immunodepleted serum. **(A)** A schematic procedure to isolate possible IgG-Gd-IgA1 CICs. Total serum with IgAN (Pmix, P5, and P10) was sequentially immunodepleted on a Tn(+) matrix to remove all anti-Tn CICs. Flow through (2^nd^ FT, ID-serum) was further used to purify IgA. **(B)** Coomassie stained gel analysis of purified IgA from total, or ID-serum (P5, P10, and Pmix). **(C)** Purified IgA from ID-serum was separated under an acidic glycerol gradient ultracentrifugation as in Fig. 2A, and each fraction was resolved and probed for antibodies, right; isotype control antibodies serve as blotting control for antibodies (n=3). **(D)** Each fr. 1 and 2 (Pmix) were mixed, and pulldown with anti-human IgG beads, and bound materials were analyzed by Western and lectin blots. Isotype IgA alone mixed with anti-human IgG beads was used as a control (n=2).

**fig. S5.**
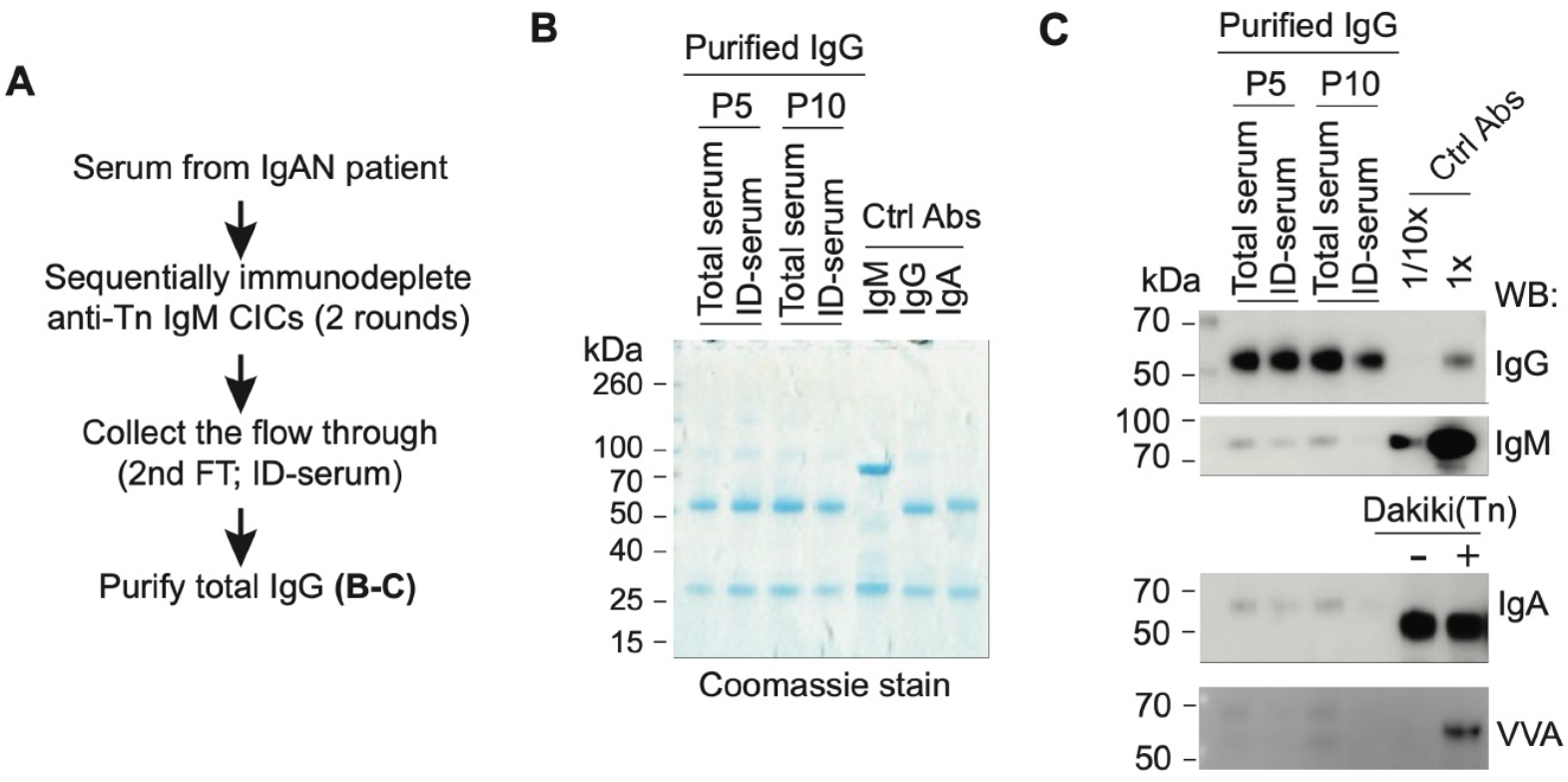
Exploration of IgG-Gd-IgA1 interaction in efficiently Asialo-BSM-immunodepleted serum. **(A)** A schematic procedure to isolate serum IgG. Total serum from IgAN patients (P5 and P10) was sequentially applied on a Tn(+) matrix to remove anti-Tn CICs. Flow-through (ID-serum) was further used for IgG purification. **(B** and **C)** Analysis of purified IgG from total or ID-serum on Coomassie-stained gel **(B)**, or SDS-PAGE-WB, probed as right **(C)**. Isotype controls at varying concentrations were used. P5, P10, and Pmix were analyzed; results from P5 and P10 are shown.

**fig. S6.**
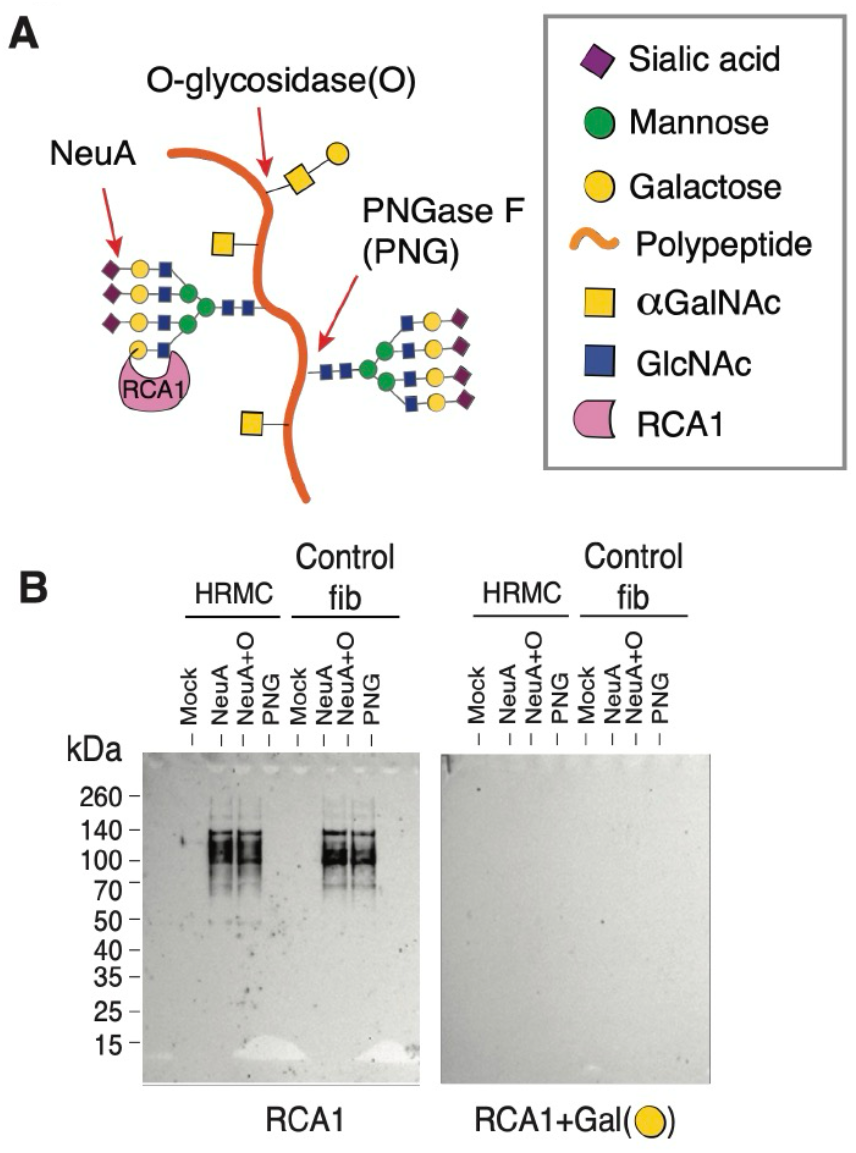
Normal galactose extension on N-glycans of HRMCs. (**A**) Schematic representation of glycan structure recognized by RCAI lectin (binds terminal β-linked galactose residues) and glycosidases site of cleavage. (**B**) HRMCs and Control fibroblast lysates were treated with the enzymes as indicated on the top. Lysates were analyzed on SDS-PAGE-LB probed RCAI (left), and RCAI+Galactose (right). Membranes from **Fig. 4**, PNA+Galactose and PNA were stripped and reprobed for RCAI (left) and RCAI+Galactose (right), respectively. n=3 independent experiments.

**fig. S7.**
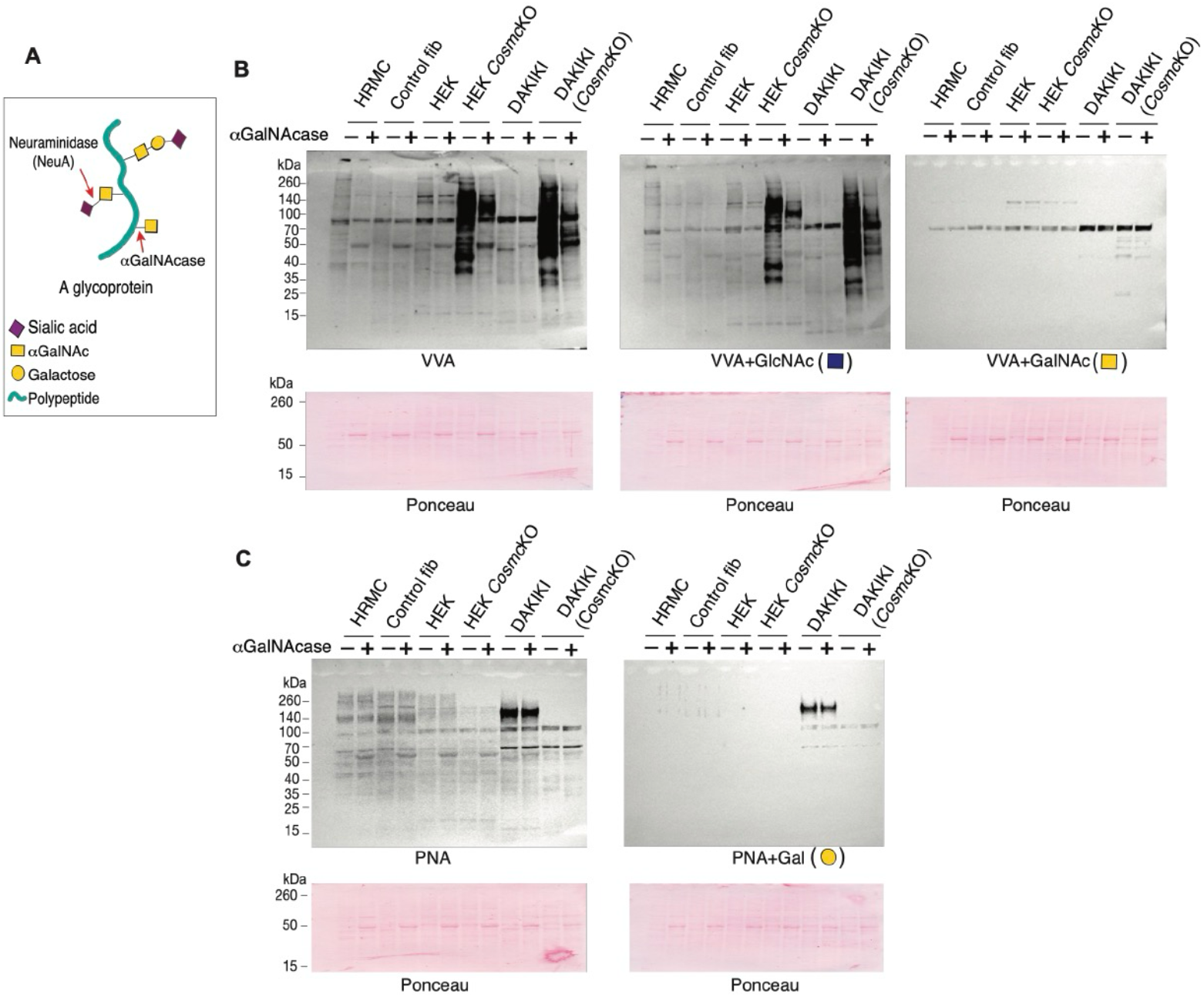
Characterization of Tn antigen expression on HRMC cells using α-GalNAcase. **(A**) Schematic representation of glycan structures and their corresponding binding lectins on a glycoprotein, arrow show cleavage sites of the glycosidases. (**B**) Lysates prepared from HRMCs and other controls were first treated with NeuA, followed by with or without α-GalNAcase (removes GalNAc from proteins) treatment as indicated. Samples were then resolved on SDS-PAGE and analyzed on Lectin blot probed with VVA lectin (binds Tn antigen) and VVA with GlcNAc (control for GalNAc inhibition) and GalNAc (inhibits VVA binding). Bottom, loading control, is Ponceau staining corresponding to the Lectin blots. (**C**) Similar to B, lysates were treated and analyzed on SDS-PAGE WB probed with PNA (binds to core 1 structure) and PNA+Galactose (Galactose inhibits PNA binding). Bottom Ponceau staining serves as a loading control. Representative example, n = 3 independent experiments.

**fig. S8.**
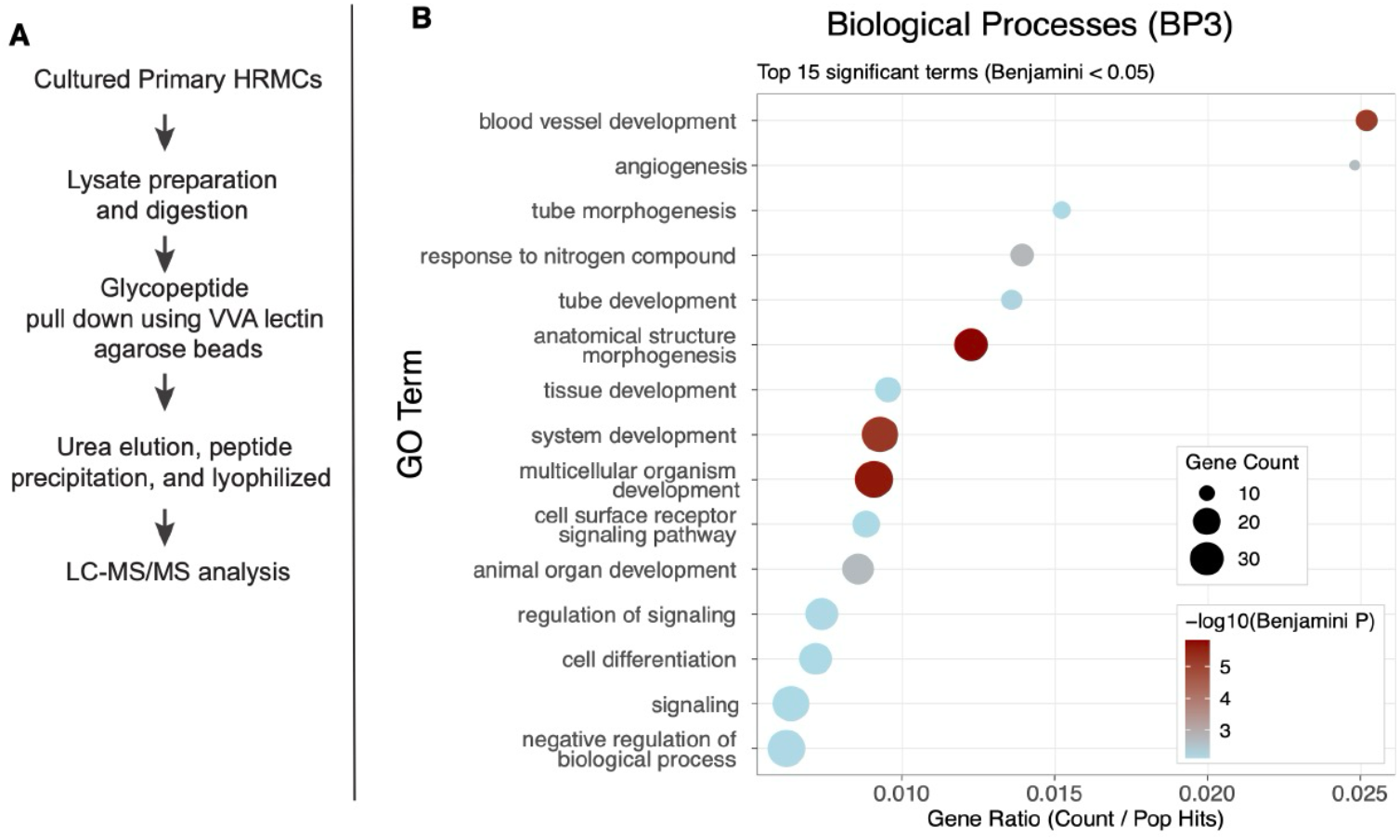
Tn glycoproteome analysis on HRMCs. **(A)** Scheme of mass spectrometry analysis of VVA-enriched materials and **(B)** Bubble plot showing enriched GO term analysis on the Tn antigen-enriched proteins for Biological Processes, level 3 (BP3). Bubble plots showing enriched GO terms from DAVID functional annotation analysis. Only terms with Benjamini-Hochberg p-values < 0.05 were considered significant. The most significant terms (ranked by FDR) are displayed, ordered by Gene Ratio (descending) for visual clarity. Gene Ratio was calculated as the proportion of significant genes associated with each term relative to the total genes annotated to that term in the reference database (Count/Pop Hits). Bubble size represents the number of genes (Count) contributing to each enrichment. Bubble color indicates the strength of statistical significance, displayed as −log10(Benjamini p-value), with darker red indicating higher significance. The x-axis shows Gene Ratio, reflecting the degree of pathway coverage, while the y-axis lists GO term names.

**fig. S9.**
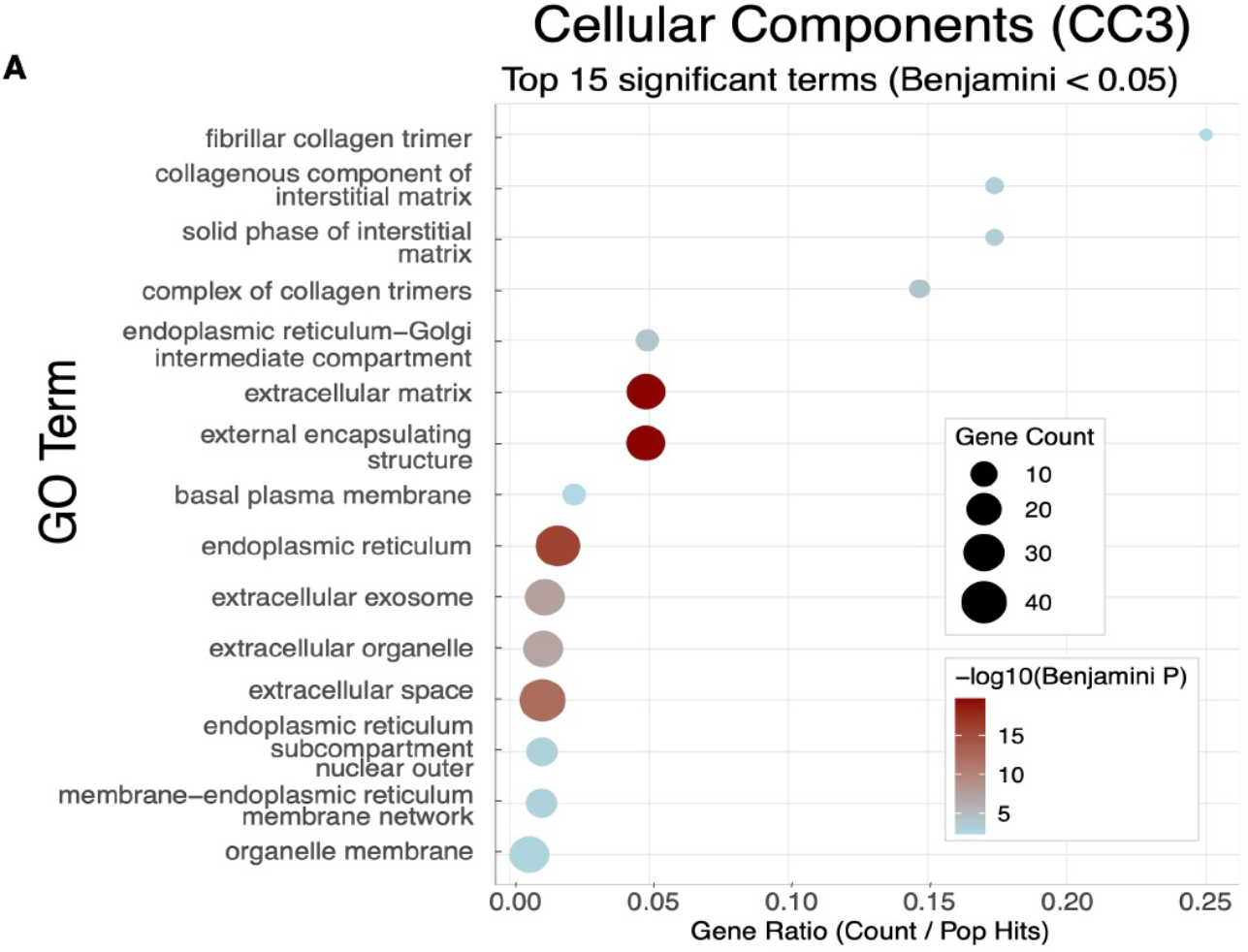
GO Term analysis on the Tn antigen-enriched proteins for Cellular Components, level 3 (CC3), as in fig. S8.

**fig. S10.**
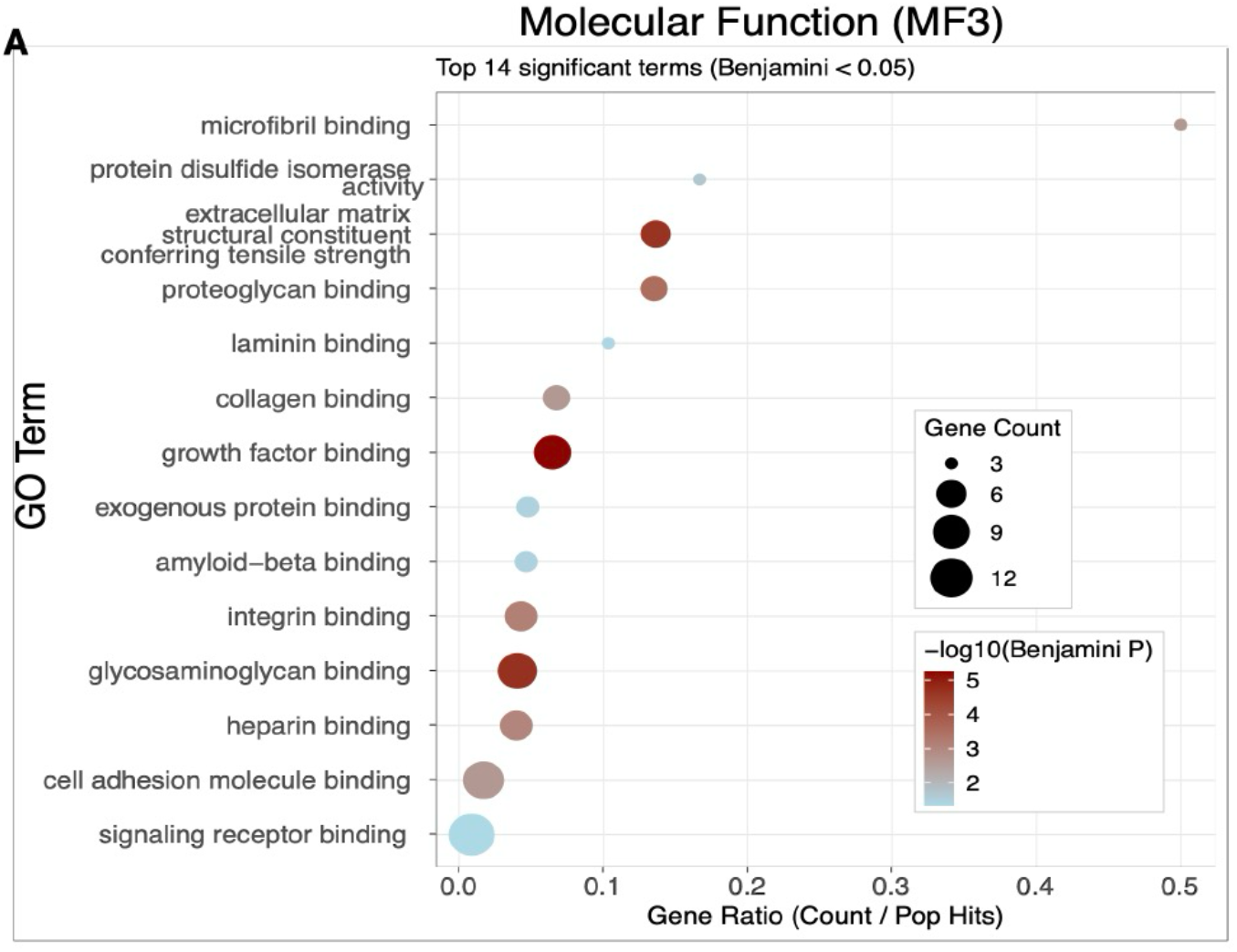
GO Term analysis on the Tn antigen-enriched glycoproteomics data for Molecular Functions, level 3 (MF3), as in fig. S8.

**fig. S11.**
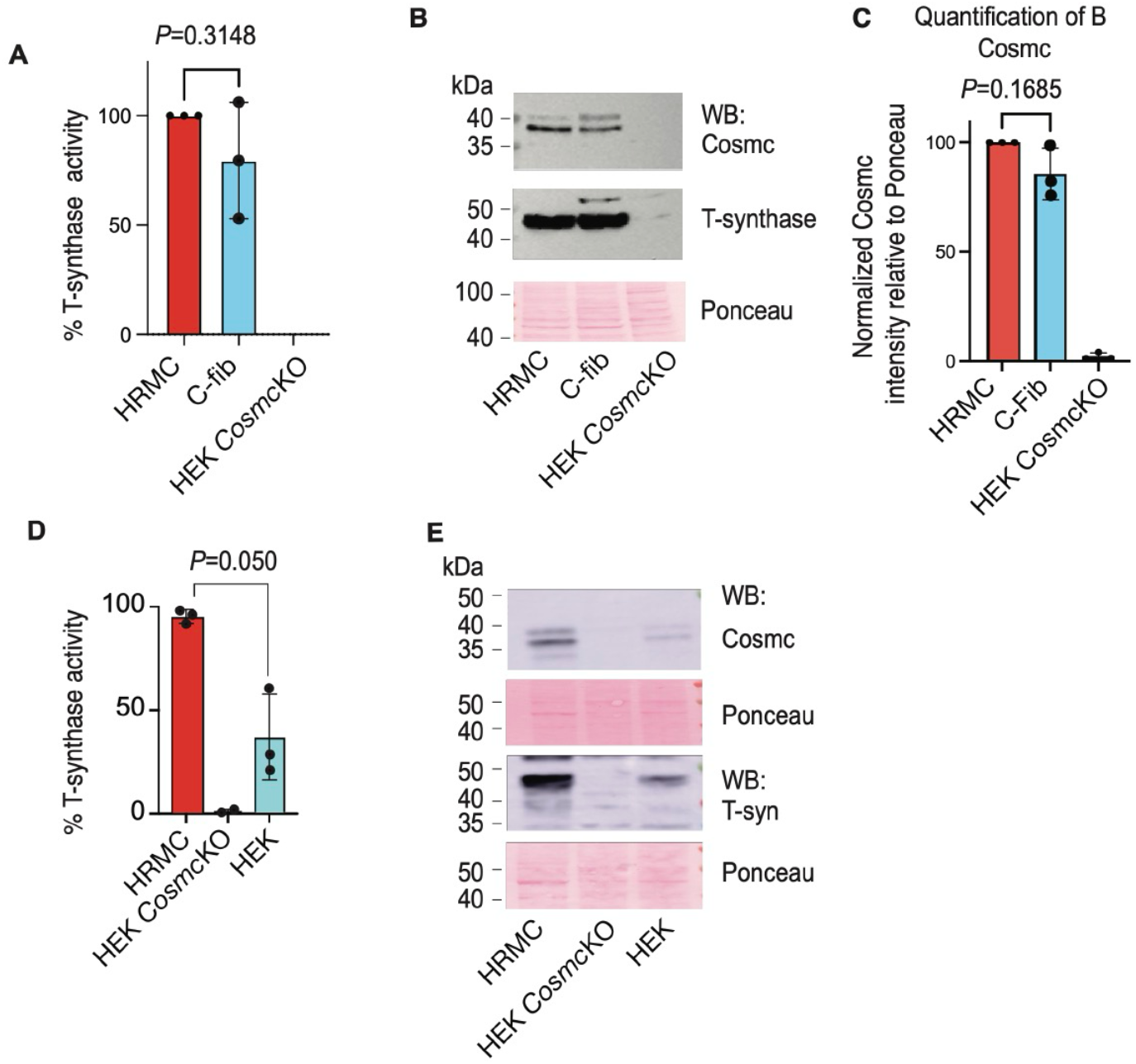
Characterization of HRMC cells in terms of Tn antigen, Cosmc, and T-synthase expression. **(A)** Whole cell lysates prepared from cultured HRMC, HEK *Cosmc*KO, and fibroblast cells were assayed for T-synthase activity (n=3 independent experiments, each with 4 replicates). (**B**) Whole cell lysates prepared as in A were analyzed on SDS-PAGE-WB probed as indicated. Ponceau stands for loading control. Cosmc membrane stripped and reprobed for T-synthase. N=3, a representative example. (**C)** ImageJ quantification of the Cosmc blot in Panel B, normalized with respective Ponceau, n=3, an average of 3, ±1SD. (**D**) Similar to panel A, whole cell lysates prepared from HRMC, HEK *Cosmc*KO, and HEK assayed for T-synthase activity (n=3 independent experiments, each with 3 replicates). (**E**) Whole cell lysates prepared in panel D analyzed using SDS-PAGE WB and probed for Cosmc and T-synthase, Ponceau staining shows respective loading controls (n=2, One of the representative images shown).

**fig. S12.**
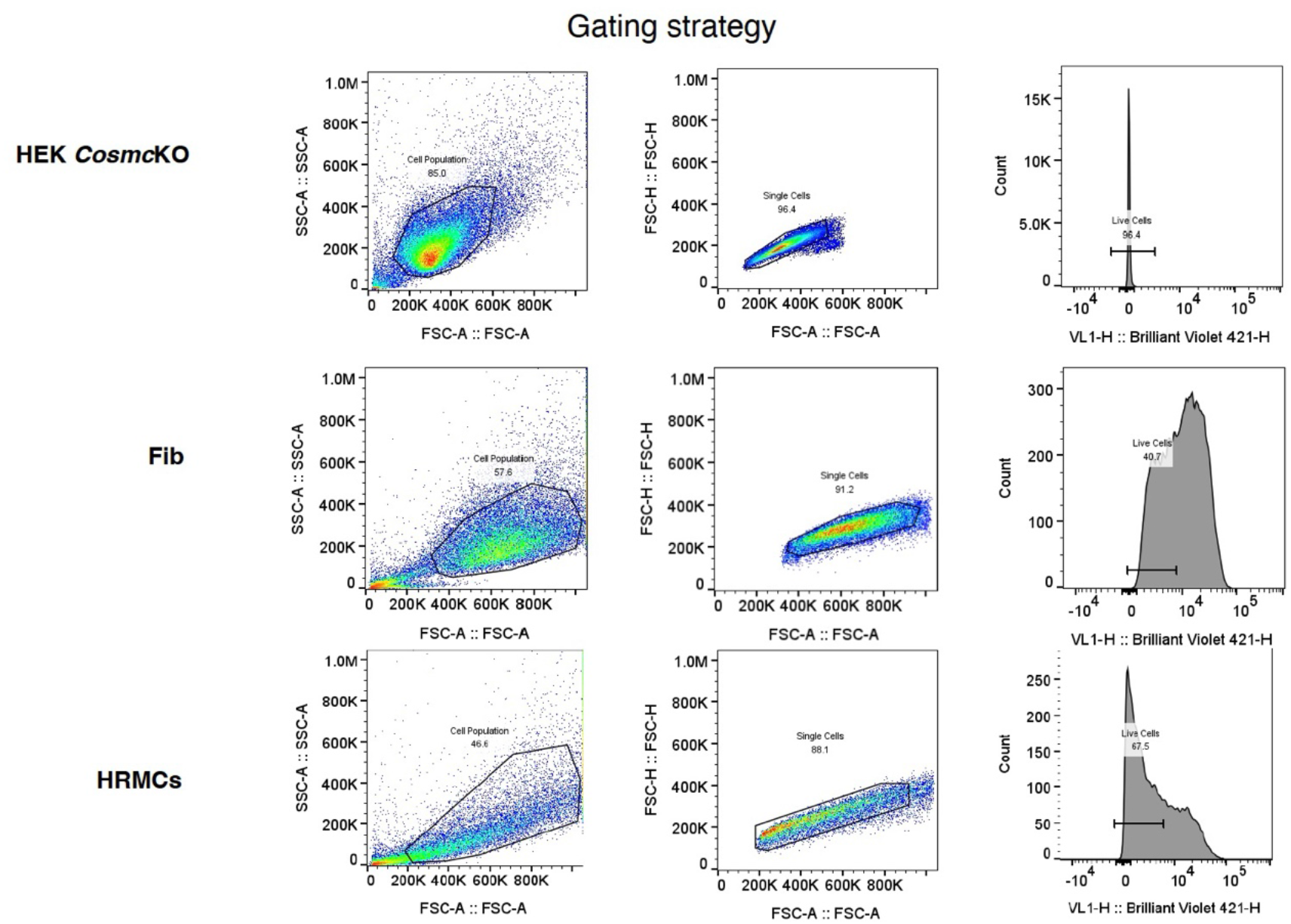
Gating strategy for Flow cytometry. Flow cytometry analysis of HEK *Cosmc*KO, fibroblast (fib), and HRMCs cells was performed (**Fig. 4D-F**), and using FlowJo software, data were generated, and a gating strategy is shown.

