## Supplemental Figures 1-12 for "IgM Antibodies Against Aberrant Glycans in IgAN Pathogenesis"

**fig. S12. Gating strategy for Flow cytometry.** Flow cytometry analysis of HEK *Cosmc*KO, fibroblast (fib), and HRMCs cells was performed (**Fig. 4D-F**), and using FlowJo software, data were generated, and a gating strategy is shown.

### Supplementary Figures

**fig. S1**

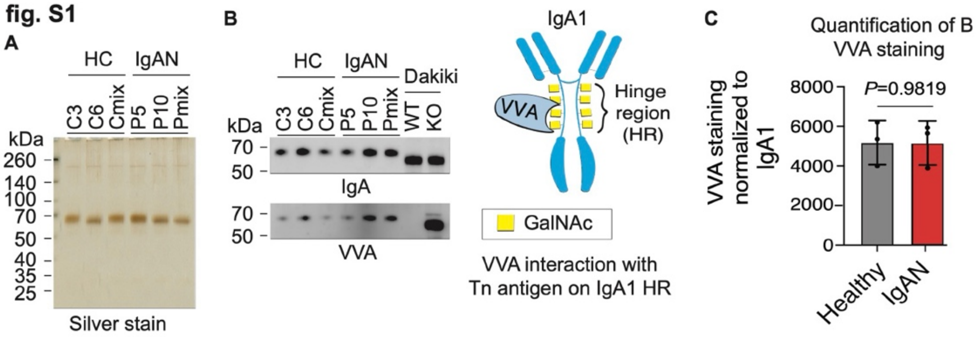

**fig. S2**

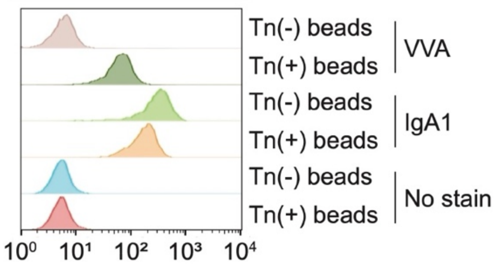

Tn(-) beads
Tn(+) beads
VVA
Tn(-) beads
Tn(+) beads
IgA1
Tn(-) beads
Tn(+) beads
No stain
$10^0$ $10^1$ $10^2$ $10^3$ $10^4$

**fig. S3**

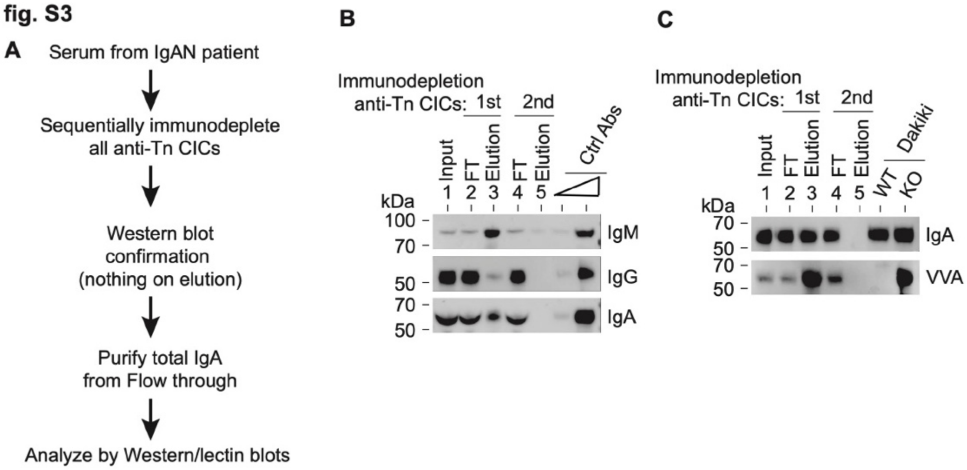

A
Serum from IgAN patient
Sequentially immunodeplete all anti-Tn CICs
Western blot confirmation (nothing on elution)
Purify total IgA from Flow through
Analyze by Western/lectin blots
B
Immunodepletion anti-Tn CICs:
1st
2nd
Input
FT
Elution
FT
Elution
Ctrl Abs
1 2 3 4 5
kDa
100
70
IgM
50
IgG
70
50
IgA
C
Immunodepletion anti-Tn CICs:
1st
2nd
Dakiki
Input
FT
Elution
FT
Elution
WT
KO
1 2 3 4 5
kDa
70
50
IgA
70
50
VVA

**fig. S4**

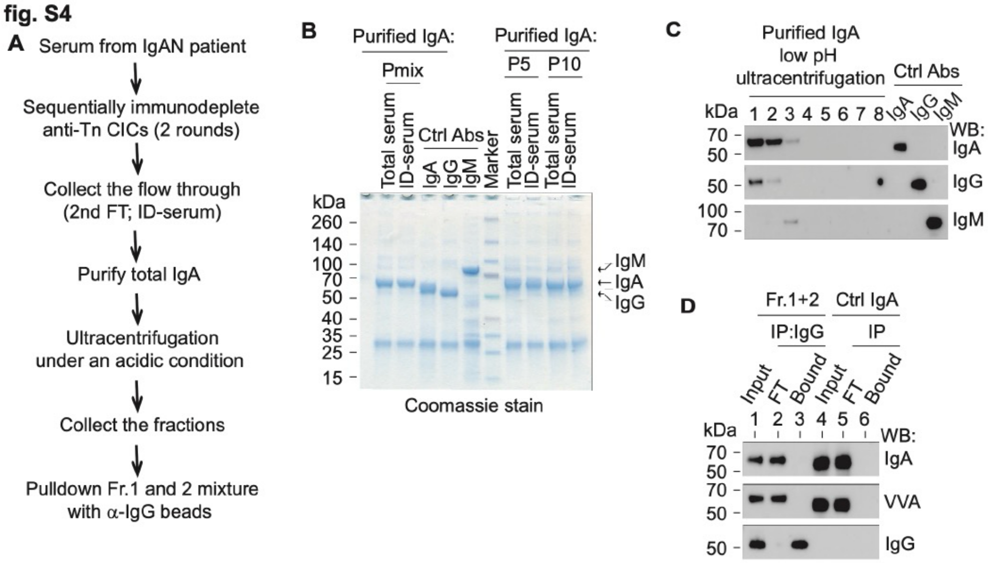

A
Serum from IgAN patient
Sequentially immunodeplete anti-Tn CICs (2 rounds)
Collect the flow through (2nd FT; ID-serum)
Purify total IgA
Ultracentrifugation under an acidic condition
Collect the fractions
Pulldown Fr.1 and 2 mixture with α-IgG beads
B
Purified IgA:
Pmix
Total serum
ID-serum
Ctrl Abs
IgA
IgG
IgM
Marker
Purified IgA:
P5
Total serum
ID-serum
P10
Total serum
ID-serum
kDa
260
140
100
70
50
40
35
25
15
IgM
IgA
IgG
Coomassie stain
C
Purified IgA low pH ultracentrifugation
1 2 3 4 5 6 7 8
Ctrl Abs
IgA
IgG
IgM
kDa
WB:
70
50
IgA
50
IgG
100
70
IgM
D
Fr.1+2
IP:IgG
Ctrl IgA
IP
Input
FT
Bound
Input
FT
Bound
1 2 3 4 5 6
kDa
WB:
70
50
IgA
70
50
VVA
50
IgG

**fig. S5**

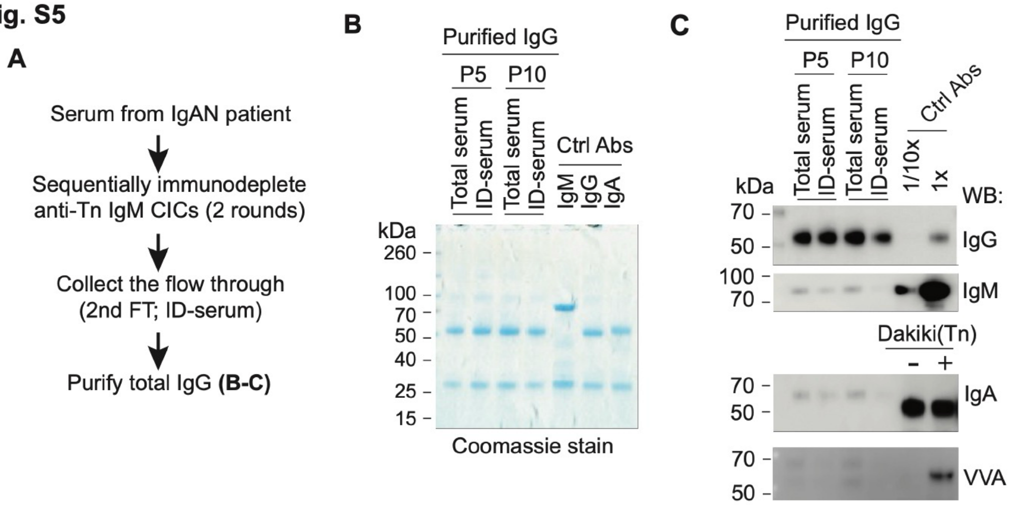

A
Serum from IgAN patient
Sequentially immunodeplete anti-Tn IgM CICs (2 rounds)
Collect the flow through (2nd FT; ID-serum)
Purify total IgG (B-C)
B
Purified IgG
P5
P10
Total serum
ID-serum
Total serum
ID-serum
Ctrl Abs
IgM
IgG
IgA
kDa
260
100
70
50
40
25
15
Coomassie stain
C
Purified IgG
P5
P10
Total serum
ID-serum
Total serum
ID-serum
Ctrl Abs
1/10x
1x
kDa
WB:
70
50
IgG
100
70
IgM
Dakiki(Tn)
-
+
70
50
IgA
70
50
VVA

**fig. S6**

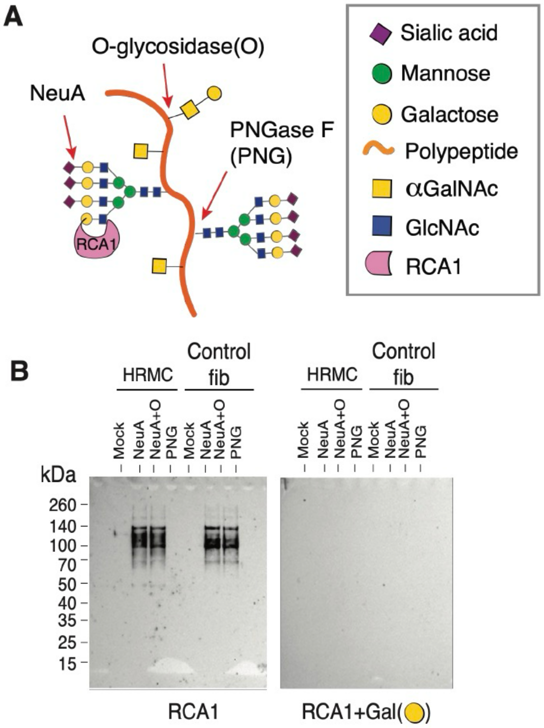

A
O-glycosidase(O)
NeuA
PNGase F
(PNG)
RCA1
Sialic acid
Mannose
Galactose
Polypeptide
αGalNAc
GlcNAc
RCA1
B
HRMC
Control fib
Mock
NeuA
NeuA+O
PNG
Mock
NeuA
NeuA+O
PNG
HRMC
Control fib
Mock
NeuA
NeuA+O
PNG
Mock
NeuA
NeuA+O
PNG
kDa
260
140
100
70
50
40
35
25
15
RCA1
RCA1+Gal( )

**fig. S7**

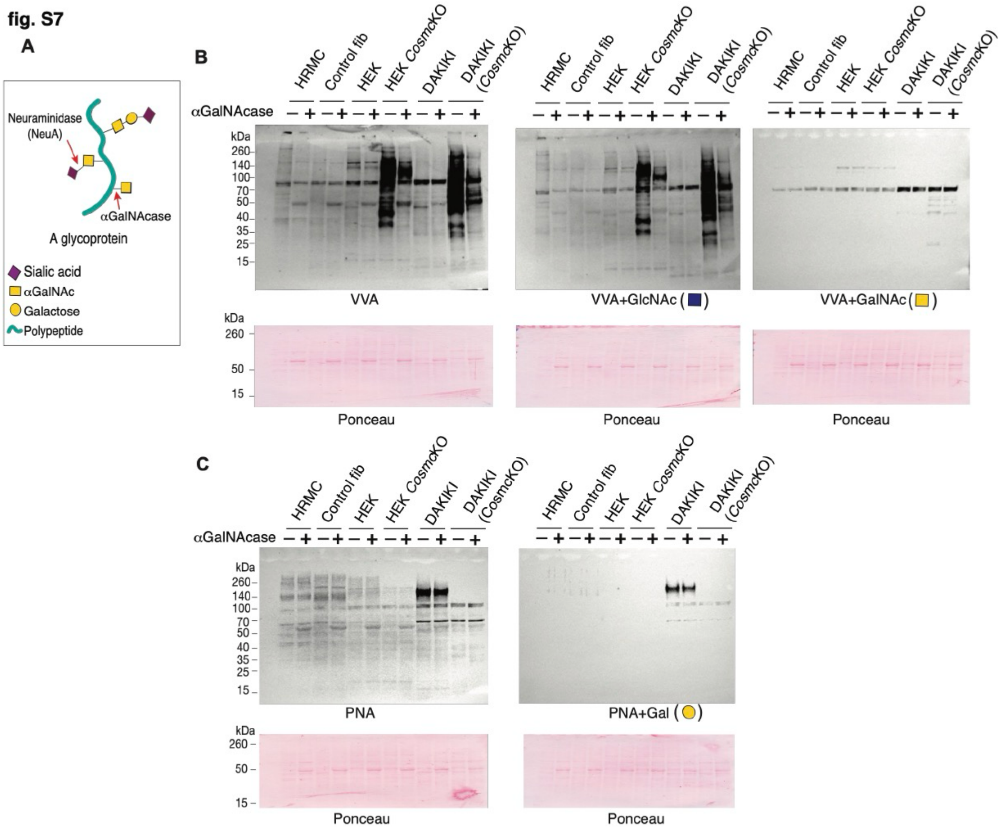


A
Neuraminidase (NeuA)
αGalNAcase
A glycoprotein
Sialic acid
αGalNAc
Galactose
Polypeptide
B
HRMC
Control fib
HEK
HEK CosmcKO
DAKIKI
DAKIKI (CosmcKO)
HRMC
Control fib
HEK
HEK CosmcKO
DAKIKI
DAKIKI (CosmcKO)
HRMC
Control fib
HEK
HEK CosmcKO
DAKIKI
DAKIKI (CosmcKO)
αGalNAcase
− + − + − + − + − + − +
− + − + − + − + − + − +
− + − + − + − + − + − +
kDa
260
140
100
70
50
40
35
25
15
VVA
VVA+GlcNAc ( )
VVA+GalNAc ( )
kDa
260
50
15
Ponceau
Ponceau
Ponceau
C
HRMC
Control fib
HEK
HEK CosmcKO
DAKIKI
DAKIKI (CosmcKO)
HRMC
Control fib
HEK
HEK CosmcKO
DAKIKI
DAKIKI (CosmcKO)
αGalNAcase
− + − + − + − + − + − +
− + − + − + − + − + − +
kDa
260
140
100
70
50
40
35
25
15
PNA
PNA+Gal ( )
kDa
260
50
15
Ponceau
Ponceau

**fig. S8**

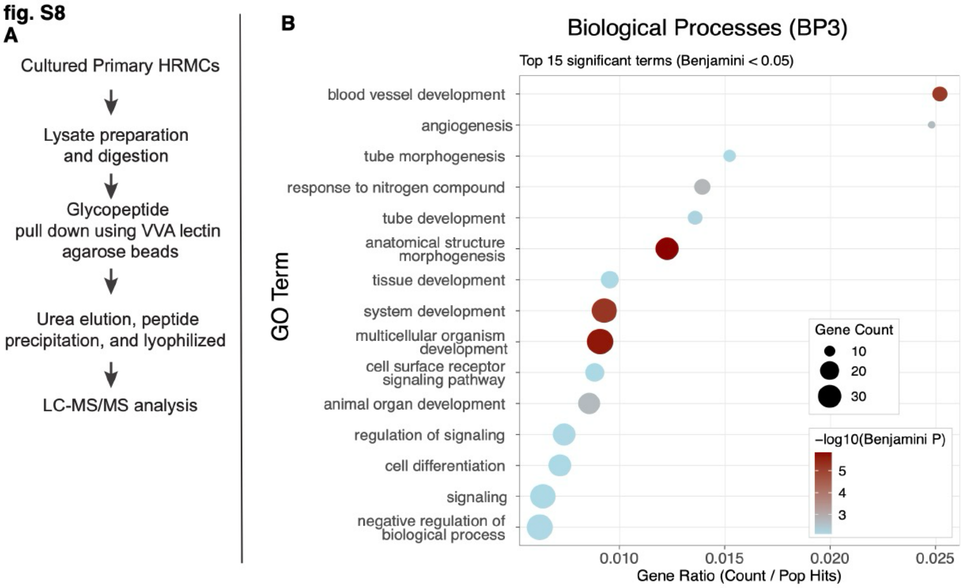

A
Cultured Primary HRMCs
Lysate preparation and digestion
Glycopeptide pull down using VVA lectin agarose beads
Urea elution, peptide precipitation, and lyophilized
LC-MS/MS analysis
B
Biological Processes (BP3)
Top 15 significant terms (Benjamini < 0.05)
GO Term
blood vessel development
angiogenesis
tube morphogenesis
response to nitrogen compound
tube development
anatomical structure morphogenesis
tissue development
system development
multicellular organism development
cell surface receptor signaling pathway
animal organ development
regulation of signaling
cell differentiation
signaling
negative regulation of biological process
Gene Count
10
20
30
−log10(Benjamini P)
5
4
3
0.010
0.015
0.020
0.025
Gene Ratio (Count / Pop Hits)

**fig. S9**

**A**

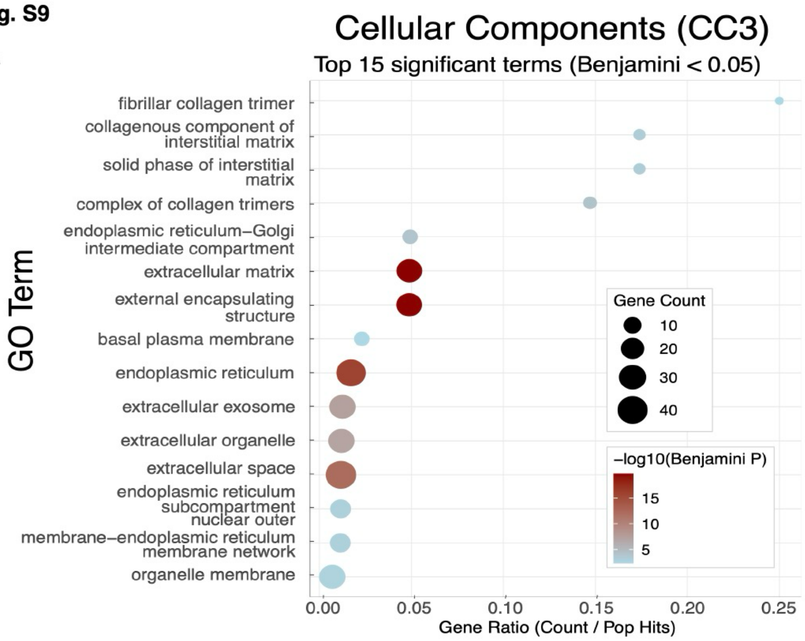

Cellular Components (CC3)
Top 15 significant terms (Benjamini < 0.05)
GO Term
fibrillar collagen trimer
collagenous component of interstitial matrix
solid phase of interstitial matrix
complex of collagen trimers
endoplasmic reticulum–Golgi intermediate compartment
extracellular matrix
external encapsulating structure
basal plasma membrane
endoplasmic reticulum
extracellular exosome
extracellular organelle
extracellular space
endoplasmic reticulum subcompartment
nuclear outer membrane–endoplasmic reticulum membrane network
organelle membrane
0.00
0.05
0.10
0.15
0.20
0.25
Gene Ratio (Count / Pop Hits)
Gene Count
10
20
30
40
–log10(Benjamini P)
15
10
5

**fig. S10**

**A**

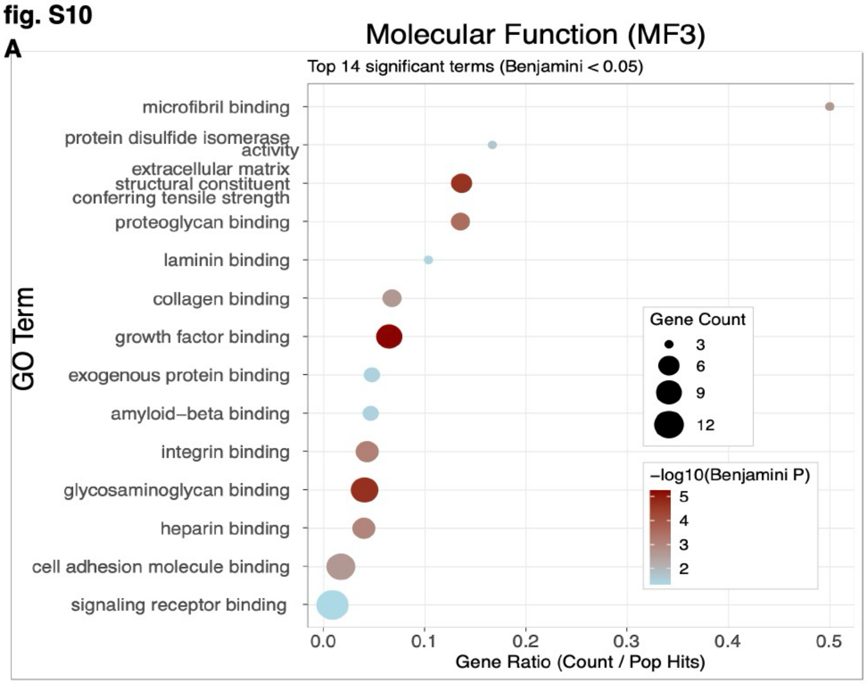


Molecular Function (MF3)
Top 14 significant terms (Benjamini < 0.05)
GO Term
microfibril binding
protein disulfide isomerase activity
extracellular matrix structural constituent conferring tensile strength
proteoglycan binding
laminin binding
collagen binding
growth factor binding
exogenous protein binding
amyloid–beta binding
integrin binding
glycosaminoglycan binding
heparin binding
cell adhesion molecule binding
signaling receptor binding
0.0
0.1
0.2
0.3
0.4
0.5
Gene Ratio (Count / Pop Hits)
Gene Count
3
6
9
12
–log10(Benjamini P)
5
4
3
2

**fig. S11**

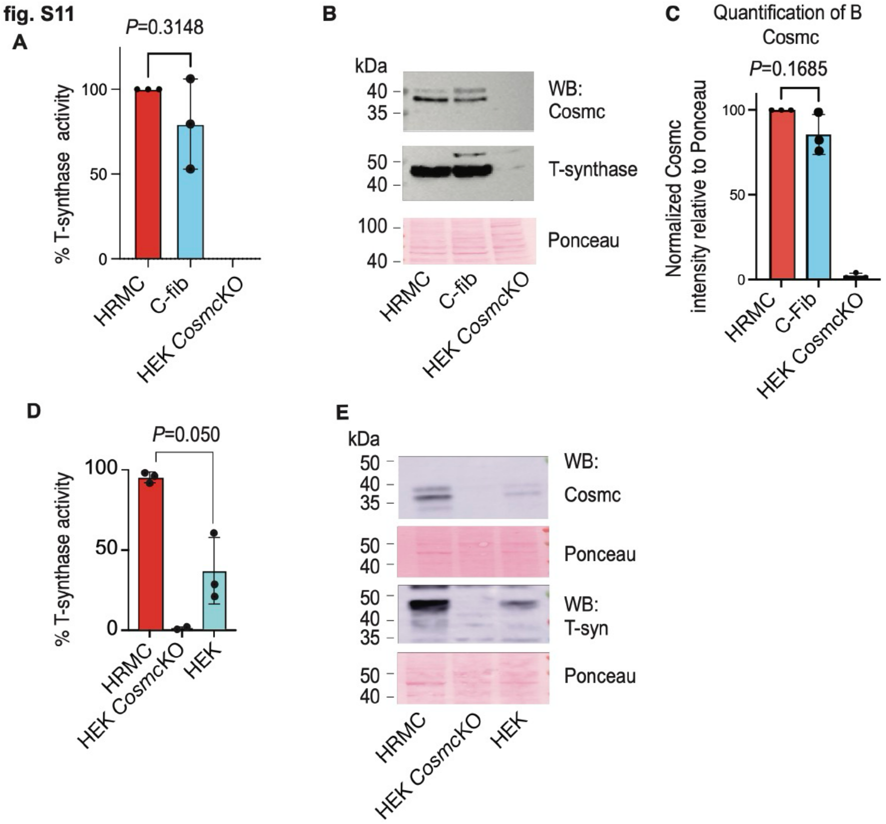

A
P=0.3148
% T-synthase activity
100
50
0
HRMC
C-fib
HEK CosmcKO
B
kDa
40
35
WB: Cosmc
50
40
T-synthase
100
40
Ponceau
HRMC
C-fib
HEK CosmcKO
C
Quantification of B
Cosmc
P=0.1685
Normalized Cosmc intensity relative to Ponceau
100
50
0
HRMC
C-Fib
HEK CosmcKO
D
P=0.050
% T-synthase activity
100
50
0
HRMC
HEK CosmcKO
HEK
E
kDa
50
40
35
WB:
Cosmc
50
40
Ponceau
50
40
35
WB:
T-syn
50
40
Ponceau
HRMC
HEK CosmcKO
HEK

**fig. S12**

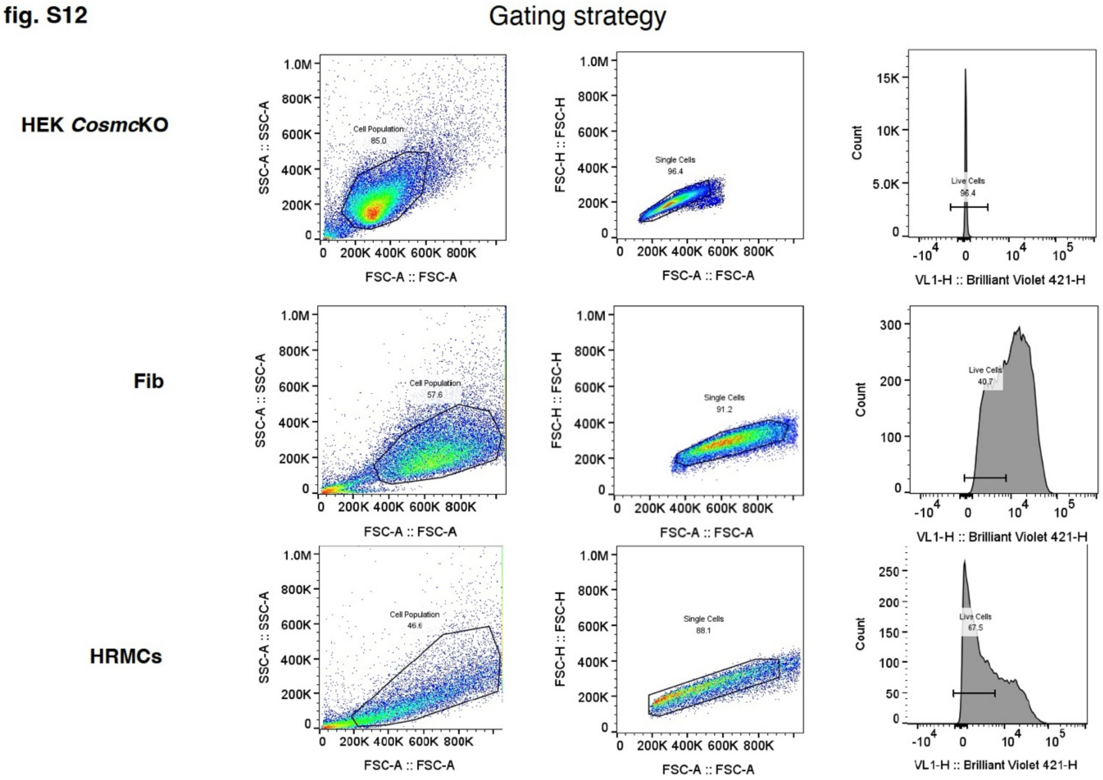

Gating strategy
HEK CosmcKO
SSC-A :: SSC-A
1.0M
800K
600K
400K
200K
0
Cell Population
85.0
0 200K 400K 600K 800K
FSC-A :: FSC-A
FSC-H :: FSC-H
1.0M
800K
600K
400K
200K
0
Single Cells
96.4
0 200K 400K 600K 800K
FSC-A :: FSC-A
Count
15K
10K
5.0K
0
Live Cells
96.4
$-10^4$ 0 $10^4$ $10^5$
VL1-H :: Brilliant Violet 421-H
Fib
SSC-A :: SSC-A
1.0M
800K
600K
400K
200K
0
Cell Population
57.6
0 200K 400K 600K 800K
FSC-A :: FSC-A
FSC-H :: FSC-H
1.0M
800K
600K
400K
200K
0
Single Cells
91.2
0 200K 400K 600K 800K
FSC-A :: FSC-A
Count
300
200
100
0
Live Cells
40.7
$-10^4$ 0 $10^4$ $10^5$
VL1-H :: Brilliant Violet 421-H
HRMCs
SSC-A :: SSC-A
1.0M
800K
600K
400K
200K
0
Cell Population
46.6
0 200K 400K 600K 800K
FSC-A :: FSC-A
FSC-H :: FSC-H
1.0M
800K
600K
400K
200K
0
Single Cells
88.1
0 200K 400K 600K 800K
FSC-A :: FSC-A
Count
250
200
150
100
50
0
Live Cells
67.5
$-10^4$ 0 $10^4$ $10^5$
VL1-H :: Brilliant Violet 421-H
